# Isavuconazole Is Associated with Less Frequent Emergence of Antifungal Resistance than Fluconazole in *Cryptococcus neoformans*

**DOI:** 10.64898/2026.12.30.777649

**Authors:** Gnanambika Sindhe, Disha Qanungo, Lindsey Burke, Jessica M. Keeran, Hanna Roucka, R. Blake Billmyre, Andrew J. Jezewski, Lukasz Kozubowski

**Affiliations:** Department of Genetics and Biochemistry, Eukaryotic Pathogens Innovation Center, Clemson University, Clemson, SC, USA; Department of Microbiology, University of Georgia, Athens GA, USA; Departments of Genetics and Infectious Disease, University of Georgia, Athens, GA, USA

**Keywords:** Azole antifungals, cryptococcal treatment, antifungal susceptibility

## Abstract

*Cryptococcus neoformans* causes cryptococcosis, which results in approximately 147,000 deaths annually, predominantly in sub-Saharan Africa. Fluconazole, a fungistatic azole, is often used because it is relatively affordable and less toxic than other alternatives. However, fluconazole resistance in *C. neoformans* can arise through aneuploidy, complicating treatment. Here, we used disk diffusion assays to compare the emergence of resistance to fluconazole and other azoles, including both clinical and agricultural compounds, to better understand the mechanisms that contribute to azole resistance in *C. neoformans*. Significant differences were observed in changes in the zone of inhibition (ZOI) over time and in the formation of colonies within the ZOI in response to equalized inhibitory concentrations of the tested azoles. Notably, treatment with isavuconazole led to fewer colonies within the ZOI during initial exposure as compared to treatments with other clinical azoles. Drug stability and cell killing assays suggested that these two factors cannot fully explain differences in the emergence of colonies within the ZOI, among tested azoles. Flow cytometry was used to assess plasma membrane integrity, cell morphology, and reactive oxygen species (ROS) accumulation. Notably, isavuconazole induced more pronounced morphological abnormalities than the other azoles tested. Isavuconazole-resistant cells, obtained independently through repeated drug exposure, showed common aneuploidies involving chromosomes 1, 4, 6, and 10, consistent with aneuploidies previously reported in fluconazole-resistant isolates. Cross-resistance study suggested cells that developed resistance to fluconazole are not cross-resistant to isavuconazole whereas isavuconazole-resistant cells show increased resistance to multiple azoles including fluconazole. Taken together, our data indicate that isavuconazole may be a superior option to fluconazole for anticryptococcal therapies.

## Introduction

*Cryptococcus neoformans* is an opportunistic fungal pathogen that causes life-threatening meningoencephalitis, particularly in immunocompromised individuals, including people living with HIV/AIDS and patients receiving immunosuppressive therapy (Perfect, 2006, Rajasingham *et al*., 2017, Denning, 2024). Fluconazole is widely used for the induction and maintenance treatment of cryptococcosis, especially in resource-limited settings such as sub-Saharan Africa (Chang *et al*., 2024). Its inclusion on the World Health Organization Essential Medicines List underscores its global importance (Piggott *et al*., 2024). However, prolonged fluconazole exposure often leads to therapeutic failure because resistance develops in fungal populations (Chen *et al*., 2015, Smith *et al*., 2015).

The mechanisms underlying antifungal resistance are multifactorial and include gene mutations, altered gene expression, chromosomal rearrangements, and adaptive stress responses (Berman & Krysan, 2020). In *C. neoformans*, fluconazole exposure, can promote aneuploidy, which contributes to adaptation and survival under drug pressure (Sionov *et al*., 2009, Sionov *et al*., 2010, Altamirano *et al*., 2017). Like other azoles, fluconazole inhibits lanosterol 14α-demethylase, encoded by *ERG11*, thereby blocking ergosterol biosynthesis and disrupting membrane integrity (Perfect, 2017).

Aneuploidy associated with fluconazole resistance in *C. neoformans*, after the initial exposure, typically involves duplication of chromosome 1 (which carries both *ERG11* and *AFR1*, a gene encoding an ABC transporter that functions as a drug efflux pump) and chromosome 4 which encodes genes contributing to integrity of endoplasmic reticulum (Sionov *et al*., 2010, Ngamskulrungroj *et al*., 2012).

Isavuconazole has emerged as a promising alternative to fluconazole because of its broad-spectrum antifungal activity, lower toxicity, and availability in both oral and intravenous formulations without nephrotoxic solubilizing agents (Lewis *et al*., 2022). It is licensed for invasive fungal infections such as aspergillosis and mucormycosis and has shown activity against *C. neoformans*, although it is not yet incorporated into most cryptococcosis treatment guidelines (Illnait-Zaragozi *et al*., 2008, Lewis *et al*., 2022).

Isavuconazole is administered as the prodrug isavuconazonium sulfate, which is rapidly converted to the active compound in the bloodstream. It has excellent oral bioavailability (>98%) and a long half-life of approximately 130 h, enabling once-daily dosing (Lewis *et al*., 2022). Its intravenous formulation does not require cyclodextrin, reducing the risk of nephrotoxicity, and it is generally associated with fewer drug-drug interactions than other triazoles, an important advantage in immunocompromised patients. There is also growing evidence that isavuconazole penetrates the central nervous system, an important consideration for cryptococcal meningitis (Schwartz *et al*., 2020). In addition, case reports have described successful treatment of cryptococcal meningitis and cryptococcoma in patients living with HIV, supporting its potential as a CNS-active antifungal agent (O’Kelly *et al*., 2021). A multicenter study published in 2016 also reported good clinical responses and tolerability in patients with cryptococcosis and other endemic mycoses (Thompson *et al*., 2016). Nonetheless, most available data derive from small studies or case series, and large randomized trials are lacking (Lewis *et al*., 2022).

The recent World Health Organization report on antifungal products in clinical and preclinical development identified isavuconazole as an underdeveloped antifungal because of limited targeted research and clinical data for cryptococcosis (WHO Antifungal agents in clinical and preclinical development: overview and analysis 2025, https://www.who.int/publications/i/item/9789240105140). This highlights an important knowledge gap and the need for additional studies to define the therapeutic potential of isavuconazole.

Here, we compare the *in vitro* emergence of antifungal resistance in *C. neoformans* after exposure to several azole antifungals, with emphasis on isavuconazole relative to fluconazole. Our results show that *in vitro* exposure to isavuconazole leads to a lower frequency of the development of resistance as compared to exposure to fluconazole, voriconazole, ketoconazole, or efinaconazole. Ploidy analysis of isavuconazole-resistant populations suggests that resistance is associated with aneuploidies previously described in fluconazole resistance. In addition, isavuconazole causes relatively more severe morphological perturbations in *C. neoformans*, which may contribute to the lower frequency of developing resistance observed in this study. We also find that isavuconazole has a higher killing potential and is more stable than fluconazole in *in vitro* susceptibility assays, which may partly explain the reduced emergence of resistance. Together, these data support isavuconazole as a potentially superior antifungal agent for cryptococcosis.

## Materials & Methods

### Strains, Media, and Growth Conditions

The wild-type *C. neoformans* strain H99 was used as the primary reference strain. Strain C1345, which expresses an additional copy of *ERG11*, was obtained from the laboratory of Dr. June Kwon-Chung at the NIH (Sionov *et al*., 2010). Cultures were maintained on YPD medium (2% yeast extract, 1% peptone, 2% dextrose, 2% agar) at ∼25°C. Disk diffusion assays were initially performed on YPD agar to assess general resistance patterns under nutrient-rich conditions. Antifungal susceptibility testing for isavuconazole and fluconazole was subsequently performed on buffered RPMI 1640 agar under three incubation conditions: ∼25°C, 37°C, and 37°C with 5% CO₂ to approximate host-relevant environments. A panel of 10 clinical *C. neoformans* isolates was included for comparison (Jezewski *et al*., 2023). Strains were maintained under the same conditions. For cross-species comparison, *Candida albicans* (strain SC5314) was included to evaluate differences in azole susceptibility across species.

### Drug Stocks

Clinical azoles included fluconazole (Alfa Aesar Cat. J62015 1g]), efinaconazole (AmBeed, Cat. A162236-1g), ketoconazole (TCI, Cat. K0045-1g), isavuconazole (AmBeed, Cat. A123222-1g), and voriconazole (TCI, Cat. V0116-1g). Agricultural azoles included difenoconazole (AK Scientific, Cat. J54364-1g), propiconazole (AK Scientific, Cat. J20629-1g), cyproconazole (AK Scientific, Cat. M229-1g), myclobutanil (MedChemExpress, Cat. HY-B2148-100mg), and tebuconazole (TCI, Cat. T2988-1g).

Stock solutions (10 mg/mL, except for fluconazole which was at 50 mg/mL) were prepared in dimethyl sulfoxide (DMSO), vortexed to ensure complete dissolution, aliquoted (100 µL), and stored at −30°C to avoid repeated freeze-thaw cycles. A fresh aliquot was used for each experiment.

### Disk Diffusion Assays

Cells were grown overnight in YPD (∼25°C, shaking), diluted, and regrown to log phase. Cultures were adjusted to 5 × 10 cells/mL, based on a cell count with the hemocytometer, and 100 µL was spread onto YPD agar plates. Drug working solutions were prepared in DMSO to achieve comparable zones of inhibition (ZOIs) at day 3 (Table S1). Ten microliters of each drug solution were applied to sterile blank disks placed at the center of plates. Plates were incubated at ∼25°C, 37°C, or 37°C with 5% CO₂. For most experiments, ZOIs were imaged either on days 3, 6, and 9, or on days 3, 5, and 7.

### Evaluation of the size of zone of inhibition

#### Image Preprocessing

Disk diffusion assay images were processed before quantitative analysis to reduce variation in background illumination, exposure, and lawn contrast resulting from differences in lighting during image acquisition while preserving fungal growth and spatial patterns of inhibition surrounding the antimicrobial disk. Because diskImageR analysis relies on pixel-intensity measurements, consistency in image geometry, resolution, background illumination, and contrast was prioritized during preprocessing (Gerstein *et al*., 2016).

Images comprised two non-overlapping analysis sets corresponding to the two disk-diffusion experiments described below: [the fluconazole/isavuconazole concentration experiment and the clinical-isolate antifungal experiment ]. Images were manually cropped in Adobe Photoshop 2026 v27.9.1.1 using the outer edge of the Petri dish as the crop boundary and constrained to a square aspect ratio. Images within each set were maintained at a common square pixel dimension without upsampling. Because the two image sets had different native cropped resolutions, images from the [fluconazole/isavuconazole concentration experiment] were processed at 724 × 724 pixels, whereas images from the [clinical-isolate antifungal experiment] were processed at 839 × 839 pixels.

Images were then converted to 8-bit grayscale, and intensity and contrast were adjusted individually using the Photoshop Levels function. Adjustments were applied to the black point, white point, and midtone values using the agar background as the primary reference. The image designated as the clear-halo reference for diskImageR, a plate containing an antimicrobial disk but no fungal growth, was used as the visual reference for background intensity for each image analysis set. The objective of these adjustments was to reduce variation in agar background brightness and overall image contrast among photographs while preserving fungal growth within the zone of inhibition without visually adding to, reducing, or obscuring that growth. Images were adjusted individually rather than by applying a uniform transformation because illumination, exposure, and lawn contrast differed among photographs.

All Levels adjustments were applied globally to the complete image. No local image features were selectively removed, masked, cloned, or otherwise altered. Final processed images were saved as JPEG files for subsequent analysis, and original and processed image files were retained separately.

#### Quantification with diskImageR

Processed disk diffusion images were quantified using diskImageR v1.1.0 from the acgerstein/diskImageR GitHub repository in R v4.3.2 with ImageJ v1.54g (Gerstein *et al*., 2016). The diskImageR ImageJ workflow measures pixel intensity along 72 radial lines at 5° intervals extending from the center of the antimicrobial disk. Measurements are averaged across the 72 lines to generate an average pixel-intensity curve as a function of distance from the disk, with higher pixel intensity corresponding to greater fungal growth. Because antimicrobial concentration decreases with increasing distance from the disk, this curve represents fungal growth across the drug gradient. The known 6-mm disk diameter was used as the spatial reference for converting image distances from pixels to millimeters.

Analyses used the typical diskImageR disk-diffusion model (typical = TRUE). The same clear-halo plate image used as the visual reference during preprocessing was used as the clearHalo reference in each diskImageR analysis. Pixel intensity immediately adjacent to the disk in this image was used to estimate plate-background intensity, which was subtracted from experimental pixel-intensity measurements before model fitting. Background-corrected data were fit with the diskImageR double-logistic model, from which radius of inhibition (RAD) values were calculated (Gerstein *et al*., 2016).

RAD20, RAD50, and RAD80 represent the distances, in millimeters from the edge of the antimicrobial disk, at which the fitted curve corresponds to 20%, 50%, and 80% reductions in growth, respectively, relative to uninhibited lawn growth (Gerstein *et al*., 2016). Larger RAD values therefore indicate greater drug susceptibility, whereas smaller RAD values indicate reduced susceptibility. In the diskImageR v1.1.0 createDataframe() output used here, the RAD20 and RAD80 column labels are reversed relative to these intended definitions, as documented in diskImageR GitHub Issue #8 ; these labels were corrected before downstream data organization. RAD50 is unaffected by this labeling error.

All three RAD thresholds were retained during initial quantification and assessment; however, RAD50 was selected as the primary measurement for downstream visualization. In these datasets, RAD20 was more sensitive to residual variation in image illumination and lawn intensity, whereas RAD80 was more affected by sparse or dispersed growth within the inhibition zone. RAD50 provided an intermediate threshold that was less sensitive to either source of variability while retaining discrimination among inhibition phenotypes.

All diskImageR outputs and fitted curves were reviewed for appropriate disk detection, agreement with visible growth patterns, and missing or malformed parameter estimates.

#### Data Organization and Figure Generation

Final diskImageR outputs were compiled into a Microsoft Excel workbook and imported into R v4.3.2 (R Core Team, 2023) using readxl v1.4.5 (Wickham & Bryan, 2025), organized using dplyr v1.1.4 (Wickham *et al*., 2023), and visualized using ggplot2 v4.0.2 (Wickham, 2016).

The [clinical-isolate antifungal dataset] comprised 30 plates representing 10 isolates and three antifungal drugs, with one plate per isolate-by-drug condition, whereas the [fluconazole/isavuconazole concentration dataset] comprised 10 plates representing two drugs and five concentrations, with one plate per drug-by-concentration condition. Each plate was photographed at three incubation time points. Measurements across time points represent repeated observations of the same experimental plate rather than independent biological replicates. These datasets were used for descriptive visualization only; no inferential statistical analyses were performed.

### MIC Test Strip Assay

Cells (strains H99 and C1345) were grown overnight in liquid YPD (∼25°C, rotation), diluted, and regrown to log phase. Cell densities were determined using a hemocytometer, and cultures were adjusted to 1 × 10 cells/mL. A 200 μL aliquot of each cell suspension was spread evenly across the surface of YPD agar plates.

Once the agar surface had dried, fluconazole (Liofilchem, Ref. 921470, 0.016–256 μg/mL) or isavuconazole (Liofilchem, Ref. 92184, 0.002–32 μg/mL) gradient diffusion strips were placed at the center of the plates. Plates were incubated at ∼25°C, 30°C, or 37°C and imaged on days 1, 2, 3, 4, and 5. Three independent biological replicates were performed for each strain, drug, and incubation condition. Images were used for qualitative assessment of antifungal susceptibility.

### Spot Assays for Drug Stability Test

To evaluate the stability and sustained antifungal activity of the azole compounds, a modified spot assay was developed. A disk containing the same drug concentration applied in previously established standard disk diffusion assays was placed at the center of a YPD agar plate, which initially contained no cells. Based on prior experiments the theoretical zone of inhibition (ZOI) for that specific drug concentration was outlined.

To evaluate whether the drug retained stability and inhibitory activity over time, cells were spotted (2 μL of culture at a density of 2.5 × 10 cells/mL) at three distinct positions relative to the disk: two within the theoretical ZOI (next to the disk) and one outside of the theoretical ZOI. The spotting schedule was staggered across three time points: day 0 (immediately after disk placement), day 3, and day 6. Plates were incubated at ∼25°C and imaged at days 3, 6 and 9 to evaluate cell growth.

### MIC Determination

MICs were determined using a modified CLSI M27-A3 broth microdilution method. Serial dilutions of each drug were prepared in YPD medium to generate a concentration range appropriate for each compound. For each well, 75 µL of drug-containing medium was combined with 75 µL of fungal suspension adjusted to a final inoculum of 1 × 10 cells/mL, resulting in a total volume of 150 µL per well.

Plates were incubated at 30°C for 72 h in a BioTek LogPhase 600 Microbiology reader to allow continuous monitoring of growth. Following incubation, optical density at 600 nm (OD600) was measured using a BioTek Epoch2 microplate reader. The MIC was defined as the lowest drug concentration that resulted in ≥80% reduction in OD600 compared to the no-drug control. Each condition was tested in duplicate within a single plate (technical replicates), and the entire experiment was independently repeated three times (biological replicates) to ensure reproducibility and robustness of the measurements.

### Cell Killing Assay

Cells were grown to log phase in liquid YPD medium and adjusted to a final density of approximately 1 × 10 cells/mL, based on a cell count with the hemocytometer, and using fresh YPD. Cultures were exposed to each antifungal compound at concentrations corresponding to the MIC and 2×MIC for 9–12 h at ∼25°C. Following drug exposure, cells were washed with phosphate-buffered saline (PBS) and resuspended in fresh YPD medium. A 100 µL aliquot of each suspension was spread onto drug-free YPD agar plates and incubated for ∼12 h to allow recovery and colony formation.

Viability was assessed microscopically by evaluating at least 100 individual cells or microcolonies per condition. Both budded and unbudded single cells that failed to form microcolonies at 12-hour time-point were classified as nonviable (dead), whereas cells forming visible microcolonies were considered viable. This method of assessment of cell viability, in contrast to counting visible colonies, prevented potential error associated with unprecise spreading of the cells on agar plates. The percentage of killing was calculated using the formula:

Percentage killing = (number of nonviable cells / total number of cells or microcolonies counted) × 100 Each condition was analyzed in biological triplicate, and mean values with standard deviations were calculated to assess variability across treatments. To assess statistical significance of the differences between treatments, data were subject to Anova analysis using Excel with alpha set to 0.05. Subsequently, a Python-based statistical workflow was used to perform Tukey’s HSD test to analyze pairwise comparisons among all the treatments (a total of 45 paired comparisons were performed for the experiment with 10 drug treatments).

### Flow Cytometry

CytoFLEX S cytometer (Beckman Coulter) was used to assess morphology, plasma membrane integrity, and reactive oxygen species (ROS) production following antifungal treatment.

Cells were adjusted to ∼1 × 10 cells/mL, based on a cell count with the hemocytometer, and using fresh YPD, and treated with antifungal compounds at 2×MIC for 12 h at 30°C with agitation. For plasma membrane integrity analysis, following drug treatments, cells were washed twice and resuspended in 50 mM sodium citrate buffer (pH ∼7.0). Propidium iodide (PI) was added to a final concentration of 10 µg/mL, and samples were incubated in the dark for 40 min with gentle agitation. Prior to acquisition, samples were sonicated for 15–20 s at ∼15% amplitude to minimize cell clumping. Data were acquired with excitation filter set at 488 nm and fluorescence collected in the PE-A channel.

For ROS detection, cells were treated under identical conditions and stained with 2’,7’-dichlorodihydrofluorescein diacetate (H₂DCFDA) at a final concentration of 20 µM in PBS. Following a 40-min incubation in the dark, cells were washed, sonicated as described above, and analyzed with fluorescence measured in the FITC channel. Mean fluorescence intensity (MFI) was used as a quantitative measure of intracellular ROS levels.

For all experiments a total of 10,000 events were recorded per sample. Control samples included unstained cells, stained untreated cells, and heat-killed cells (for PI assays) to define gating parameters and ensure accurate interpretation of results.

### *In vitro* Development of Isavuconazole Resistance and the assessment of cross-resistance

To investigate the nature of resistance to isavuconazole (ISA), an iterative exposure strategy using disk diffusion assays was employed. During the initial exposure to ISA, *C. neoformans* (strain H99) rarely produced colonies within the zone of inhibition (ZOI) (Figure 1). Therefore, initially, cells were collected from the edge of the ISA-based ZOI after 9 days of incubation at ∼25°C on the YPD media plate containing the ISA-containing disk. These edge-derived cells, representing the subpopulation exposed to subinhibitory ISA concentrations, were inoculated into drug-free YPD liquid medium and incubated for 4 days with shaking (with daily refreshing) at ∼25°C. After the 4-day drug-free passage, the culture was split into two fractions. One fraction was directly subjected to a second disk diffusion assay using the same drug (ISA) as well as all other tested azoles. The second fraction was passaged for an additional 8 days (total of 12 days in drug-free media), with daily subculturing, before being subject to disk diffusion assay again with all tested azoles. This design allowed assessment of the acquisition and stability of resistance as well as the cross-resistance with other azoles. For comparative purposes, parallel cultures, derived from colonies found in ZOIs based on fluconazole (FLC) and voriconazole (VOR) exposures, were processed in an identical manner.

**Figure 1.**
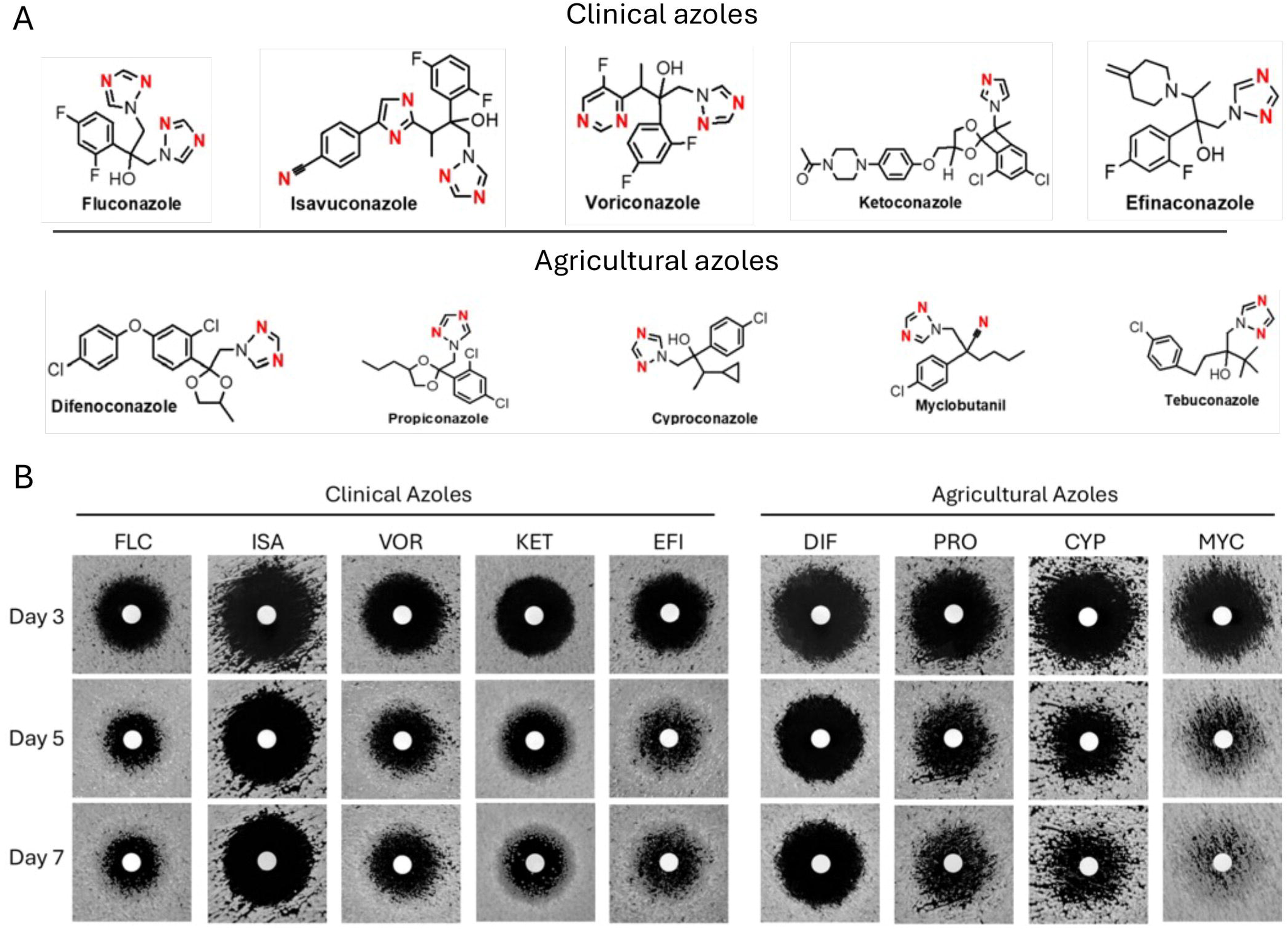
A. Chemical structures of the azole antifungals utilized in this study. B. Disk diffusion assay, performed on YPD media at ∼25°C, reveals unequal responses of *C. neoformans* (strain H99) to the panel of 5 clinical and 4 agricultural azoles.

Following the second exposure to ISA, plates were incubated for 9 days to allow for potential emergence of resistant colonies. Colonies that appeared within the ZOI were considered to contain cells with increased resistance and/or tolerance. Colonies from 10 non-overlapping areas (each area containing ∼1-5 “resistant” colonies) within the ISA-based ZOI were moved to 10 Eppendorf tubes containing 200 μL of YPD media, vortexed and directly plated onto YPD media containing the ISA disk. Those 10 pates showed increased ISA resistance (smaller ZOI radius as compared to the non-exposed cells). From each of those 10 ISA-based ZOIs, cells from the edge of the ZOI were collected, moved to 200 μL of YPD, plated on YPD media and exposed again to ISA-containing disk. After 3-day incubation at ∼25°C, relatively smaller ZOIs formed indicative of increased resistance to ISA. From 5 of those plates, cells were scraped from the edge of the ZOI and moved to YPD liquid media containing 2xMIC concentration of ISA. A part of those cultures was incubated at ∼25°C overnight and subsequently processed for DNA sequencing. The other part was washed in PBS and processed for assessing the level of resistance using the E-test.

### Genomic DNA Extractions from Isavuconazole Resistant

#### C. neoformans Strains

Genomic DNA was extracted from the five isolated ISA-resistant *C. neoformans* cultures using a cetyltrimethylammonium bromide (CTAB)-based protocol. Briefly, 1–2 mL of overnight cultures grown in YPD (with or without ISA at MIC or 2×MIC to maintain selective pressure) were harvested by centrifugation at 10,000 × g for 2 min. Cell pellets were resuspended in 500 µL CTAB extraction buffer (2% CTAB, 100 mM Tris-HCl [pH 8.0], 20 mM EDTA, 1.4 M NaCl, 1% polyvinylpyrrolidone). Next, 0.5 mm glass beads were added, and cells were mechanically lysed by vigorous vortexing for 5–7 min.

Samples were incubated at 65°C for 30 min to facilitate cell lysis and nucleic acid release. An equal volume of chloroform was added, and samples were mixed gently and centrifuged at 12,000 × g for 10 min to separate phases. The aqueous phase (∼650 µL) was transferred to a new tube, and DNA was precipitated by adding an equal volume of cold isopropanol followed by centrifugation. The resulting DNA pellet was washed with 70% ethanol, air-dried, and resuspended in 50 µL nuclease-free water.

DNA concentration and purity were assessed using a NanoDrop spectrophotometer, and samples were stored at −30°C until sequencing.

#### Whole-Genome Sequencing and Analysis

Whole-genome sequencing (WGS) was performed by SeqCenter on genomic DNA isolated from independently derived isavuconazole-resistant strains. Paired-end sequencing libraries were prepared using standard Illumina-compatible protocols. Illumina sequencing was performed on an Illumina NovaSeq X Plus sequencer in one or more multiplexed shared-flow-cell runs, producing 2x151bp paired-end reads. Demultiplexing, quality control and adapter trimming was performed with bcl-convert1 (v4.2.4).

Raw sequencing reads were aligned to the *C. neoformans* reference genome (Janbon *et al*., 2014) using BWA-MEM (Li & Durbin, 2009). Resulting SAM files were converted to BAM format, sorted, and indexed using SAMtools (Li *et al*., 2009), and duplicate reads were marked using Picard tools. Read groups were added to each sample prior to downstream analysis.

Local realignment around indels and base quality recalibration were performed using the Genome Analysis Toolkit (GATK) (McKenna *et al*., 2010). Variant calling was conducted using GATK HaplotypeCaller, and variants were filtered to retain high-confidence single nucleotide polymorphisms (SNPs) with QUAL ≥ 20. Insertions and deletions (indels) were excluded from downstream analyses using VCFtools (Danecek *et al*., 2011). Variant annotation was performed using snpEff (Cingolani *et al*., 2012).

For copy number and aneuploidy analysis, read depth was calculated across the genome in defined bins. Coverage normalization was performed by dividing the read depth of each bin by the median coverage of the respective sample. Because centromere annotations were not available in the reference GFF3 file, putative centromeric regions were inferred as extended regions of low coverage and excluded from normalization analyses. All analyses were performed using standard bioinformatics pipelines, and consistency across biological replicates was used to confirm recurrent aneuploidy patterns.

## Results and Discussion

### Isavuconazole Exhibits Reduced Emergence of Resistance in *C. neoformans*

Fluconazole heteroresistance in *C. neoformans* refers to the ability of subpopulations to grow at drug concentrations above the MIC (Sionov *et al*., 2009, Moreira *et al*., 2025). In disk diffusion assays, this phenomenon is observed as colonies appearing within the zone of inhibition (ZOI) (Huang *et al*., 2024). Importantly, those colonies appear with a relative delay compared to colonies formed by non-exposed cells. Furthermore, most cells in those late-coming colonies are predicted to proliferate at the drug MIC. In contrast to heteroresistance, azole tolerance in *C. neoformans* is estimated based on the number of relatively slow growing colonies (usually a small fraction of the population) that appear within the ZOI relatively early, along with the colonies outside of ZOI and which are predicted to contain cells towards which the MIC remains the same as compared to the initial population. While *C. neoformans* heteroresistance has been extensively studied with respect to fluconazole, less is known about resistance emergence in response to other azoles.

To address this, we tested a panel of clinical and agricultural antifungals, characterized by various chemical structures, for their ability to support resistance emergence (Figure 1A). Tested compounds were as follows: 5 clinical drugs (three oral antifungals: fluconazole (FLC), isavuconazole (ISA) and voriconazole (VOR), and 2 topical antifungals: ketoconazole (KET) and efinaconazole (EFI)) and 5 agricultural azole antifungals (difenoconazole (DIF), propiconazole (PRO), cyproconazole (CYP), myclobutanil (MYC), and tebuconazole (TEB, which was tested in a subset of experiments)) (Figure 1A). To assess the development of resistance, a modified version of the disk diffusion assay was utilized. Unlike in the standardized test according to the National Committee for Clinical Laboratory Standards (NCCLS) M44-P method (Otto *et al*., 2023), our test was performed with the use of YPD media, and the cultures were grown at ∼25°C. Our goal was to evaluate the ability of *C. neoformans* to develop colonies within the zone of inhibition (ZOI) over time under conditions where the drug was the only source of stress (Huang *et al*., 2024). Two parameters were evaluated: (i) reduction of the ZOI radius over time and (ii) appearance of colonies within the ZOI over time. As the MIC values varied among the tested compounds (Table 1), to ensure comparability, drug amounts applied to the disk were adjusted to produce similar ZOIs at day 3.

**Table 1.**
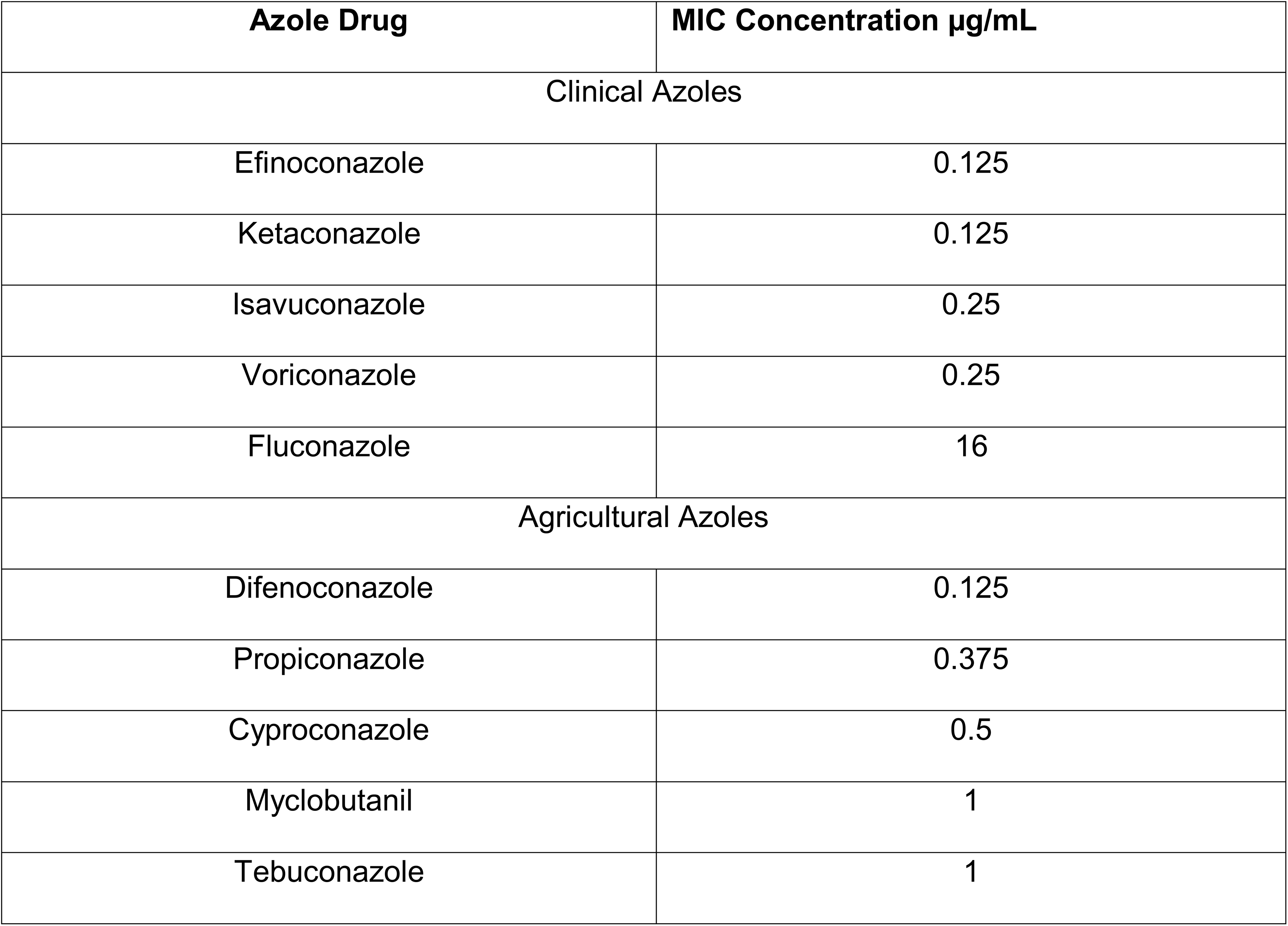
Experimentally derived MIC concentrations of azole antifungals using a modified microbroth dilution method.

| **Azole Drug** | **MIC Concentration µg/mL** |
|---|---|
| Clinical Azoles |  |
| Efinoconazole | 0.125 |
| Ketaconazole | 0.125 |
| Isavuconazole | 0.25 |
| Voriconazole | 0.25 |
| Fluconazole | 16 |
| Agricultural Azoles |  |
| Difenoconazole | 0.125 |
| Propiconazole | 0.375 |
| Cyproconazole | 0.5 |
| Myclobutanil | 1 |
| Tebuconazole | 1 |

Despite comparable initial inhibition (similar size of the ZOI at day 3), *C. neoformans* (strain H99) exhibited distinct responses to different azoles over time (Figure 1B). At day 3 there was no evidence for tolerance to any of the tested compounds, as no clearly distinguished colonies were found within ZOI at day 3 in any of the treatments. Treatments with FLC, VOR, KET, and EFI resulted in progressive reduction of the ZOI beyond day 3 and the appearance of colonies within the ZOI, indicative of heteroresistance and/or tolerance towards those azoles. In contrast, in the ISA-treated sample, the radius of the ZOI remained similar over the course of 7 days with relatively rare colony formation within the ZOI over the same period. Similar infrequent colony growth within ZOI was observed for the treatment with DIF among agricultural azoles (Figure 1B). Particularly striking was the treatment with MYC with the highest number of colonies visible within the ZOI at day 7, among tested compounds (Figure 1B).

This initial experiment suggested ISA is unique among clinical azoles tested here with notably infrequent appearance of colonies within the ZOI over time. To test the possibility that infrequent colonies within the ISA-based ZOI resulted from a relatively higher effective drug concentration, a titration experiment was performed in which ISA and FLC were compared. FLC was selected for comparison as it is the most utilized azole to treat cryptococcosis. Strikingly, across a range of concentrations, ISA consistently produced fewer or no colonies within the ZOI compared to FLC, even when ISA-based ZOI sizes at day 3 were smaller than those produced by FLC (Figure 2A). In addition, the reduction of the size of the ZOI over time, measured based on the DiskImageR method (Gerstein *et al*., 2016), was more evident when cells were exposed to FLC as compared to ISA treatments (Figure 2B). These findings indicate that reduced resistance emergence when cells are treated with ISA is not explained by higher effective dosing, compared to FLC treatment.

**Figure 2.**
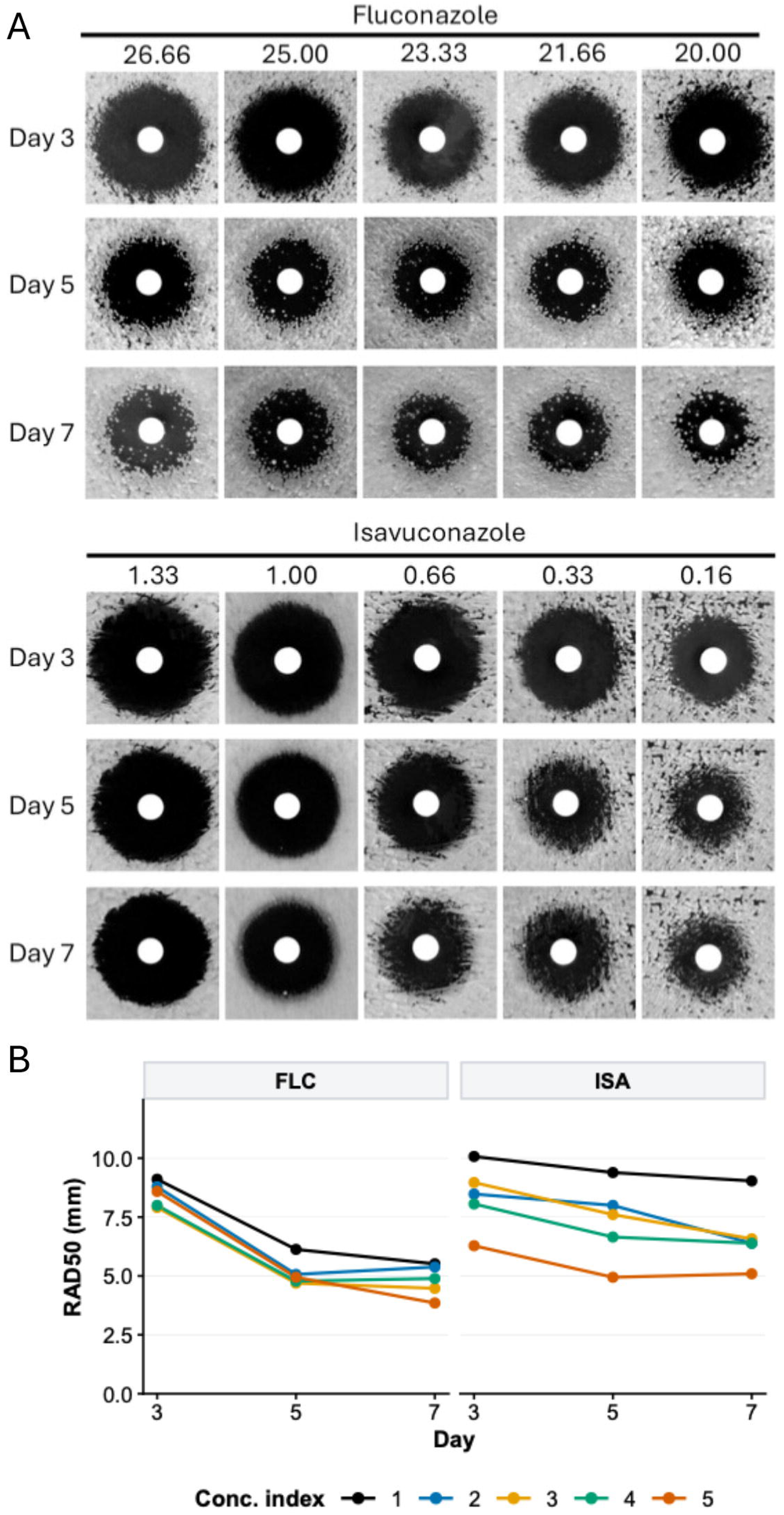
*C. neoformans* (strain H99) develops less frequent colonies within the ZOI when treated with ISA as compared to FLC. A. Disk diffusion assay was performed on YPD media at ∼25°C with a range of concentrations of each drug (indicated are μg of each drug added to the disk). B. The radius of inhibition (the size of ZOI) was estimated with the use of the DiskImageR method (Gerstein *et al*., 2016) and the values were plotted for each drug treatment as a function of time.

The difference between FLC and ISA treatments was further validated across a panel of 10 clinical *C. neoformans* isolates that were subject to treatments with ISA, FLC, and VOR (Figure 3A). While strain-dependent variability in ZOI size at day 3 was observed, most strains developed colonies within the ZOI in response to FLC and VOR already at day 6, whereas colony formation was minimal or absent under ISA treatment even at day 9 (Figure 3A). Diminishment of the size of ZOI over time was also more evident for either FLC or VOR treatment in contrast to ISA in most isolates (Figure 3B).

**Figure 3.**
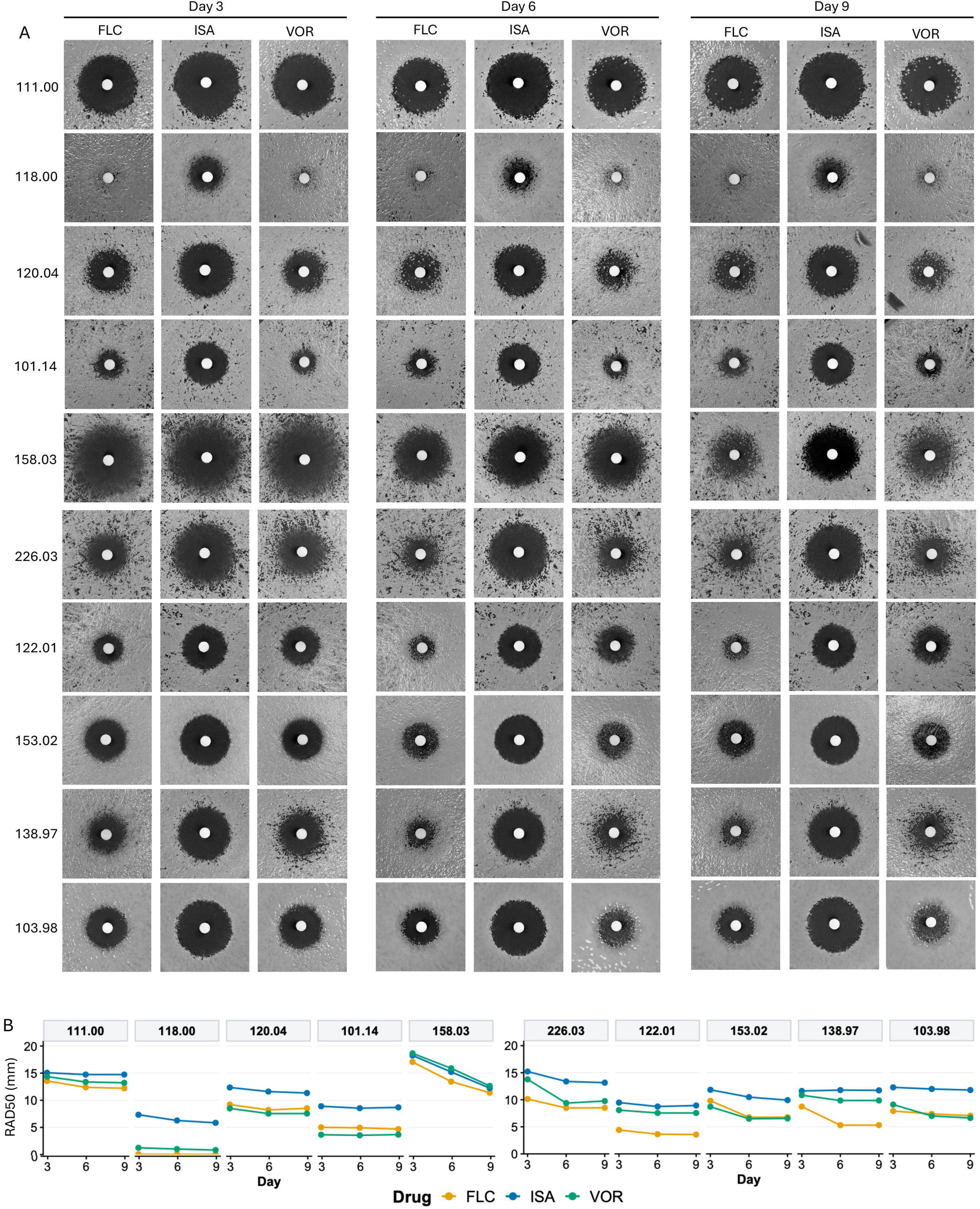
Response of 10 clinical isolates of *C. neoformans* to FLC, ISA, and VOR, analyzed based on disk diffusion assay. A. Images of plates were taken at day 3, 6, and 9 of incubation at 25°C. B. Size of the ZOI was determined for each of the treatments and timepoints and the change of the ZOI diameter was plotted as a function of time for each drug treatment.

Importantly, this effect did not correlate with initial ZOI size, suggesting that resistance emergence is not solely dependent on baseline susceptibility.

Under host-mimicking conditions (RPMI medium, 37°C, 5% CO₂), ISA similarly suppressed colony formation within the ZOI, supporting the physiological relevance of this observation (Figure S1). In contrast to *C. neoformans*, *Candida albicans* did not show this differential response, as both FLC and ISA led to colony formation within the ZOI (Figure S2). These results suggest that reduced resistance emergence to ISA is clinically relevant and is species-specific.

### Drug Stability Contributes to but Does Not Fully Explain Resistance Patterns

To assess whether drug instability contributed to resistance emergence, we developed a “delayed” disk diffusion assay to evaluate persistence of antifungal activity over time. While all compounds retained similar level of activity for at least 3 days, differences emerged at later time points (Figure 4). ISA, KET, DIF, and TEB showed relatively higher stability, as compared to other tested compounds (Figure 4). Importantly, stability did not fully correlate with resistance outcomes. Although ISA and DIF were both relatively stable and showed minimal resistance emergence, KET and TEB, also stable, still supported colony formation within the ZOI (Figure 1 and Figure 4). These findings suggest that drug stability contributes to but does not solely determine differences in resistance emergence among tested azoles as observed in the disk diffusion assay.

**Figure 4.**
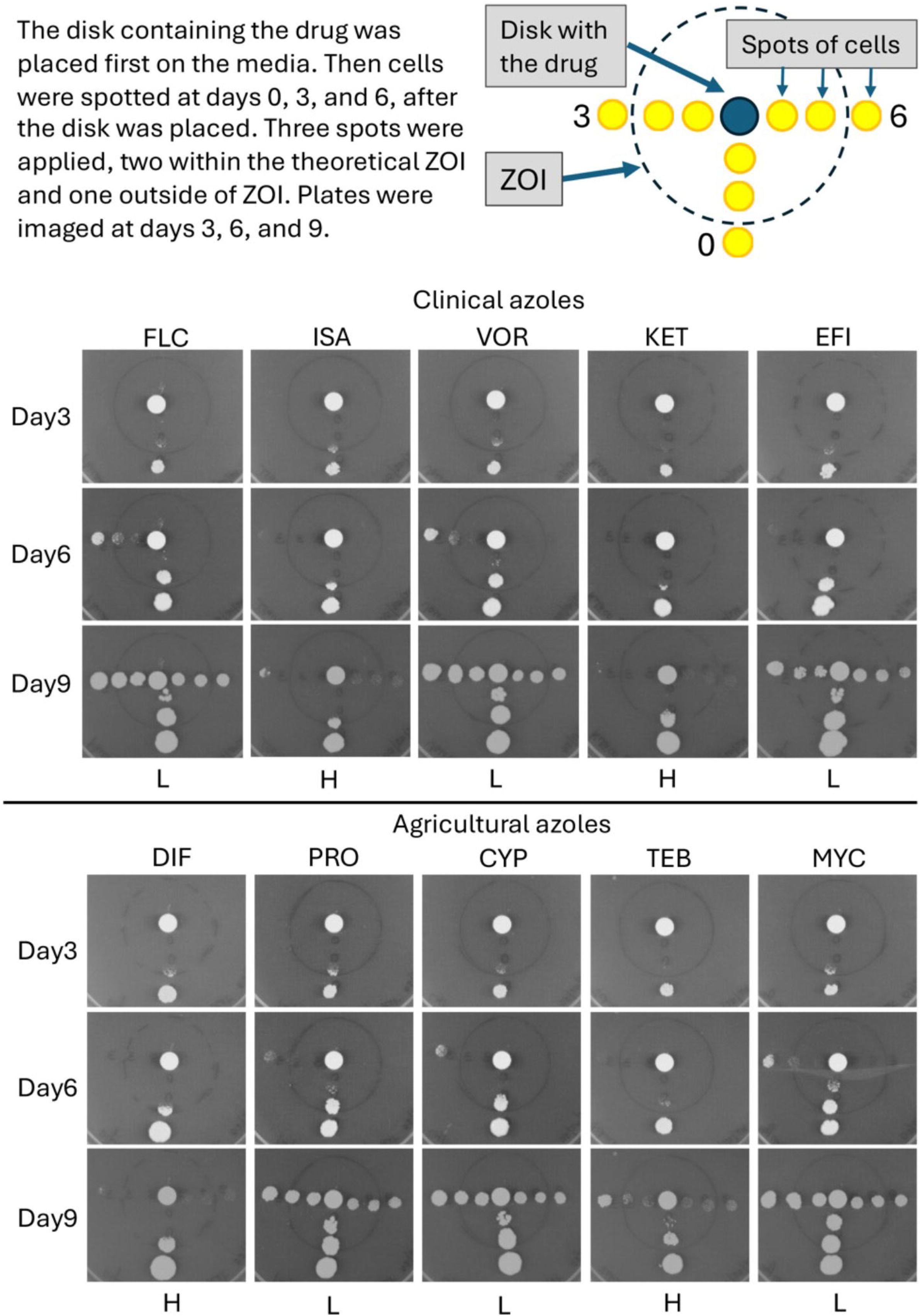
The azole compounds exhibit unequal stability when applied to the disk in the disk diffusion assay. The “delayed” disk diffusion assay, performed on YPD media at ∼25°C, was utilized to estimate the stability of each azole compound. The schematic on the top explains the principle of the assay which is described in text in more detail. Based on the results, the compounds were classified as having a relatively high (H) or low (L) stability.

### Isavuconazole exhibits a higher fungicidal activity as compared to some of the other azoles

One potential explanation for limited colony growth within the ISA-based ZOI is that ISA exhibits considerably higher fungicidal activity as compared to other azoles. To test the potential of the azole compounds to kill *C. neoformans*, cells were treated in liquid YPD-based cultures at ∼25°C, with the azoles added at concentrations equal to their respective MIC or 2xMIC. To assess the percentage of dead cells, treated cells were spread on YPD drug-free media and number of single cells (presumed dead) versus microcolonies (representing live cells) were counted under the microscope after 12 hours of incubation in drug-free media at ∼ 25°C. The average (based on three biological replicates) percentage of dead cells ranged between 11 and 21% (Figure 5). For the experiment performed at 1xMIC, among a total of 45 pairwise comparisons between 10 tested azoles, only six pairs showed statistically significant difference in percentage of inviable cells after the treatment. Importantly, all six pairs implicated ISA as having a higher killing potential as compared to other six azoles which included FLC, KET, EFI, CYP, MYC, and PRO. Similar analysis performed for the 2xMIC experiment indicated two cases with significantly higher number of inviable cells: ISA compared to either KET or CYP. Interestingly, treatments at 2xMIC did not lead to statistically significant increase in inviable cells as compared to 1xMIC for any of the tested compounds, implying that at 1xMIC the compounds exhibit the maximum “killing” potential. These results suggest that, although all tested azoles are primarily fungistatic, ISA may exhibit a moderately higher fungicidal activity as compared to some of the other azoles, including FLC.

**Figure 5.**
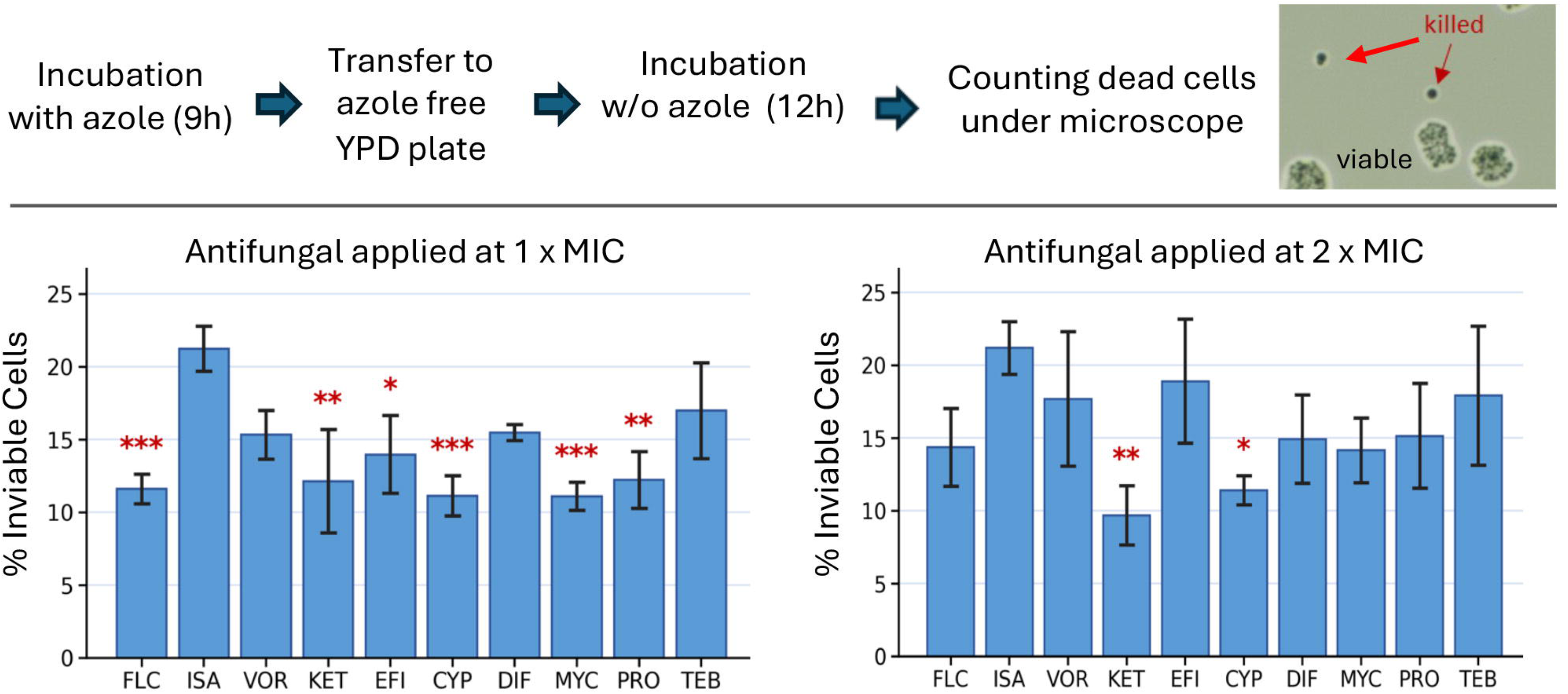
The azole compounds exhibit unequal killing effect. *C. neoformans* (strain H99) was subject to treatments with the azole compounds at concentrations equal to MIC or 2xMIC and the percentage of dead cells was evaluated microscopically. Graphs depict mean values with standard deviations based on 3 replicates. Treatments found as causing significantly less cell death as compared to treatment with ISA are indicated with an asterisk based on Tukey-adjusted comparisons vs. ISA treatment.

### Membrane Damage and ROS Production

FLC treatment has been shown to result in an increase of reactive oxygen species (ROS) and plasma membrane (PM) damage (Peng *et al*., 2018). We tested if treatment with ISA leads to a more pronounced increase in ROS and/or more extensive PM damage, as compared to FLC and KET. Propidium iodide staining revealed high levels of membrane permeability in cells treated with all three azoles, with similar proportions of PI-positive cells across treatments (Figure S3A). Despite limited cell death (Figure 5), these results suggest substantial membrane disruption.

Similarly, all three azoles induced reactive oxygen species (ROS) production relative to untreated controls, but no significant differences were observed between drugs (Figure S3B). Thus, differences in resistance emergence are unlikely to be explained by differential ROS induction and/or PM damage.

### Isavuconazole Induces Pronounced Morphological Changes

Flow cytometry and microscopy revealed that ISA, FLC and KET disrupted cellular morphology; however, ISA induced the most pronounced changes (Figure 6). The proportion of cells with normal morphology was lowest in ISA-treated samples, consistent with severe perturbation of cell size and structure (Figure 6). These morphological effects may contribute to the reduced emergence of resistance observed with ISA.

**Figure 6.**
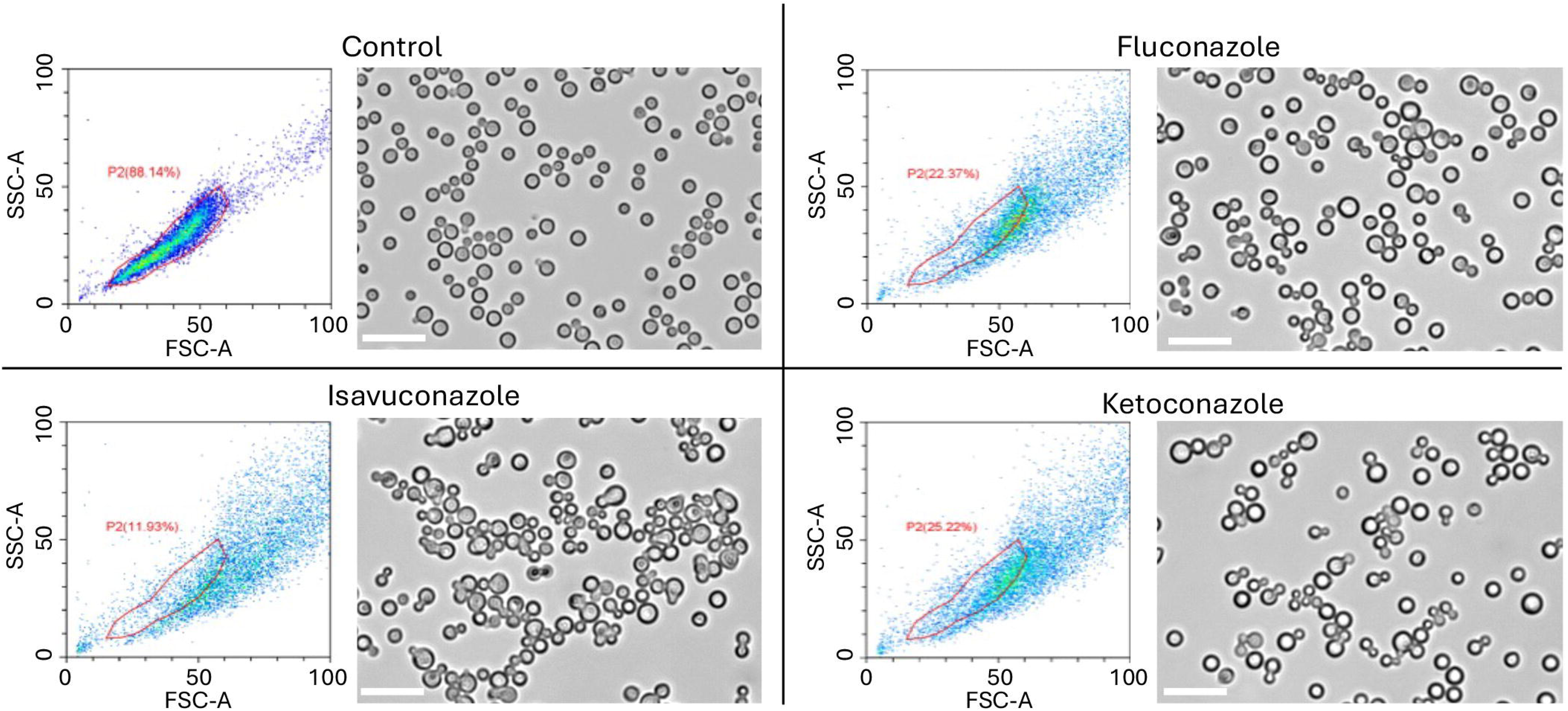
ISA induces the most prominent morphological alterations among tested clinical azoles. Flow cytometry and brightfield microscopy were used to assess morphological changes in *C. neoformans* following 12-hour exposure to FLC, ISA, or KET. Forward scatter (FSC-A) and side scatter (SSC-A) plots represent cell size and granularity, respectively. Representative flow cytometry plots illustrate population shifts. The untreated control displayed a highly uniform population, with 88.14% of cells falling within the P2 gate established based on normal morphology. Drug-treated samples showed a marked reduction in the P2 population: FLC (22.37%), KET (25.22%), and ISA (11.93%), indicating increased cellular heterogeneity and altered morphology. Corresponding brightfield images support flow cytometry findings, showing morphological disruptions such as increased clumping and variation in cell size in treated samples. Notably ISA-treated cells exhibited the most pronounced enlargement and aggregation, suggesting enhanced cellular stress or cell cycle arrest. Scale bars correspond to 25 microns.

### Cross-Resistance and Stability of Resistance Phenotypes

Exposure of *C. neoformans* to agricultural azoles can result in cross-resistance to clinical azoles (Bastos *et al*., 2018, Drakulovski *et al*., 2023). However, cross-resistance of isolates resistant to ISA has not been investigated. To further characterize ISA resistance, we assessed cross-resistance and the stability of resistance following drug-free passaging. Cells derived from colonies within the ZOI (for FLC and VOR) or from the ZOI edge (for ISA) were passaged in drug-free medium for either 4 or 12 days and re-exposed to azoles.

After 4 days of passaging in drug-free media, FLC-derived resistant populations showed a pronounced increase in resistance and tolerance to FLC, characterized by reduced ZOI size and abundant colony formation within the ZOI at day 3, respectively (Figure 7). Notably, strains derived from FLC-based ZOI did not exhibit increased resistance to other azoles including ISA or VOR, indicating limited cross-resistance from FLC to other clinical azoles (Figure 7). Furthermore, resistance to FLC was relatively stable: even after 12 days of passaging in drug-free media, the resistant phenotype was retained (Figure 7).

**Figure 7.**
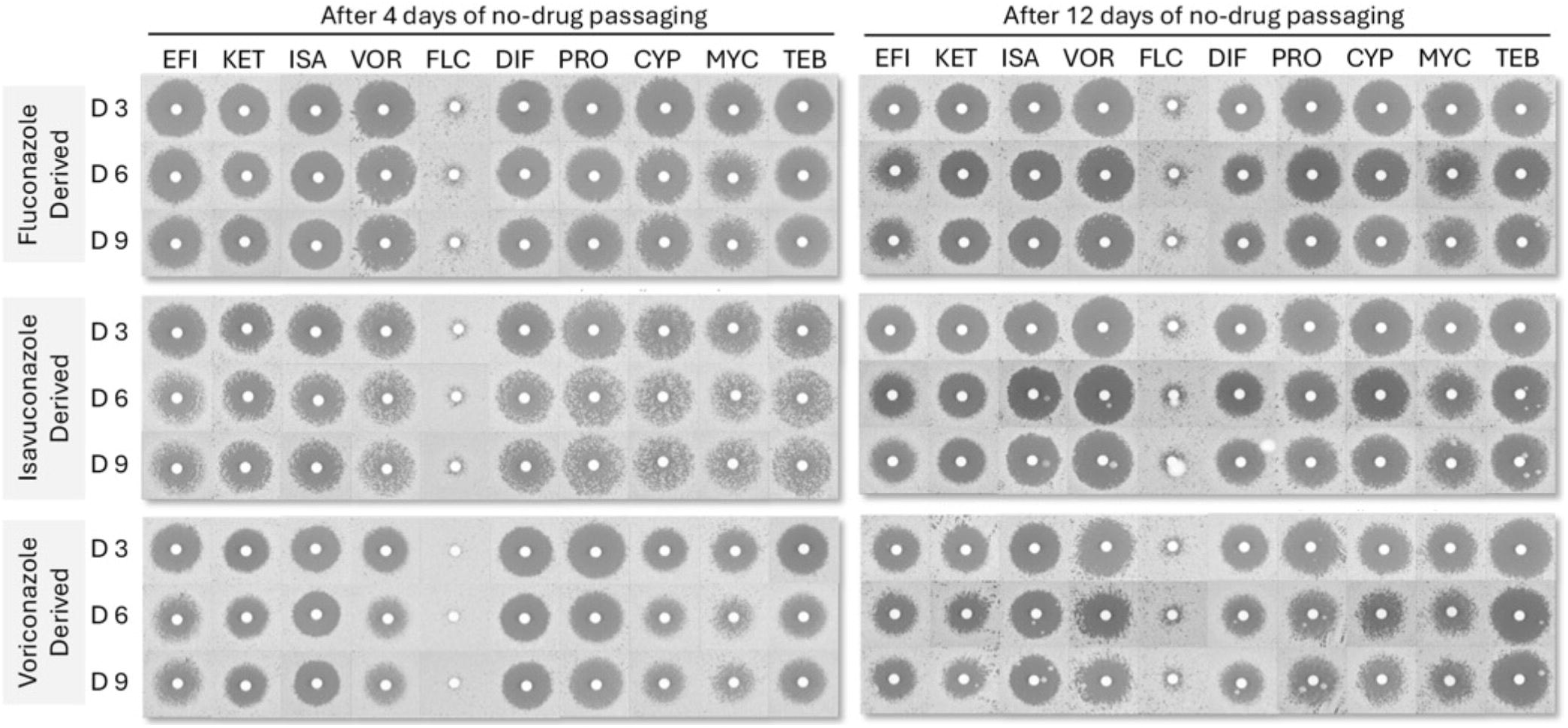
Temporary cross-tolerance and persistence of FLC resistance in *C. neoformans* following azole re-exposure. Colonies derived from within or at the rim of the zone of inhibition (ZOI) following exposure to FLC, ISA, or VOR were passaged in drug-free YPD media before re-plated onto YPD plates containing the same or different azoles to assess cross-resistance. After 4 days of passaging in drug-free media, cells derived from all 3 drugs showed cross-resistance/tolerance to multiple azoles. Cells derived from FLC and VOR-based ZOIs exhibited substantial cross-tolerance to all the drugs except ISA upon re-exposure. In contrast, ISA-derived colonies showed various levels of increased tolerance/resistance to all the drugs and nearly complete resistance to FLC. When drug resistant strains were passaged for 12 days in drug free media, transient nature of azole resistance/tolerance was evident for ISA and VOR but not FLC. Only FLC-derived population of cells retained strong resistance, while ISA and VOR-derived populations lost resistance/tolerance, demonstrating the reversible nature of their adaptation. Note non-cryptococcal colony contamination within the ZOIs of some samples plated after the 12-day passage.

After 4 days of passaging in drug-free media, VOR-derived resistant populations displayed increased resistance and tolerance to VOR and exhibited cross-resistance to some other azoles, including FLC, suggesting partial overlap in resistance mechanisms between these two azoles (Figure 7). In contrast, these populations did not show an increase in resistance to ISA and did not display significant tolerance to ISA, indicating that ISA-based inhibition is less affected by resistance mechanisms selected by exposure to VOR (Figure 7).

After 4 days of passaging in drug-free media, ISA-derived populations initially exhibited only increased tolerance to ISA, with colonies appearing near the ZOI edge (Figure 7). Interestingly, these populations exhibited cross-resistance to FLC and increased tolerance to multiple azoles, including agricultural compounds, suggesting that once ISA tolerance/resistance emerges, it can confer broader adaptive advantages.

Resistance/tolerance derived from ISA and VOR exposures was less stable than that developed upon exposure to FLC. After 12 days of passaging in drug-free media, both ISA- and VOR-derived populations reverted to baseline susceptibility, losing both resistance and tolerance phenotypes (Figure 7). This contrasts sharply with FLC-derived resistance, which remained stable over the same period. These findings indicate that resistance to ISA and VOR is more transient and dependent on continued drug pressure, whereas FLC resistance is more durable.

### Resistance to Isavuconazole Requires Repeated Exposure and Involves Aneuploidy

There are at least two possible explanations for a relatively infrequent occurrence of colonies within the ISA-based ZOI upon initial exposure to ISA: 1. ISA elicits an inhibitory activity towards presently unknown physiological process, in addition to the known effects on Erg11. Accordingly, evolution of resistance during the initial exposure to ISA would require selection of relatively more complex aneuploidies, which would decrease the chance of developing resistance. 2. ISA-based mode of action is no different from inhibitory activity of FLC while resistance may still require increased copy number of various genes in addition to *ERG11*. This would contrast with populations that develop resistance to FLC for which an extra copy of chromosome 1 or *ERG11* gene is sufficient to support resistance (Sionov *et al*., 2010).

One prediction according to these two scenarios would be that an extra copy of the *ERG11* gene, which is sufficient to increase resistance to FLC (Sionov *et al*., 2010), would not be effective in driving resistance towards ISA. To test this possibility, we took advantage of a strain that possesses an extra copy of *ERG11* on chromosome 3 (strain C1345) (Sionov *et al*., 2010) and evaluated susceptibility to ISA as compared to FLC using the E-Test susceptibility assay at three temperatures, ∼25, 30, and 37°C. The strain C1345 exhibited substantially reduced sensitivity to FLC compared with wild type (H99), particularly at 25 and 30°C, where distinct inhibition zones were largely absent (Figure 8 and S4). In contrast, ISA maintained well-defined inhibition zones in both strains across all tested temperatures (Figure 8 and S4). Although C1345 generally exhibited higher apparent ISA inhibition endpoints than H99, the magnitude of this difference was considerably smaller than that observed with FLC, suggesting that the additional *ERG11* copy possibly provides a greater advantage against FLC than ISA. Differences between the two antifungals were also evident in the development of colonies within the inhibition zones during prolonged incubation at 37°C. By Day 4, discrete colonies were observed in all three FLC replicates for both strains, compared with none of the ISA replicates (Figure 8, and S4). By Day 8, these colonies remained present in all six FLC plates but were observed in only one of the six ISA plates.

**Figure 8.**
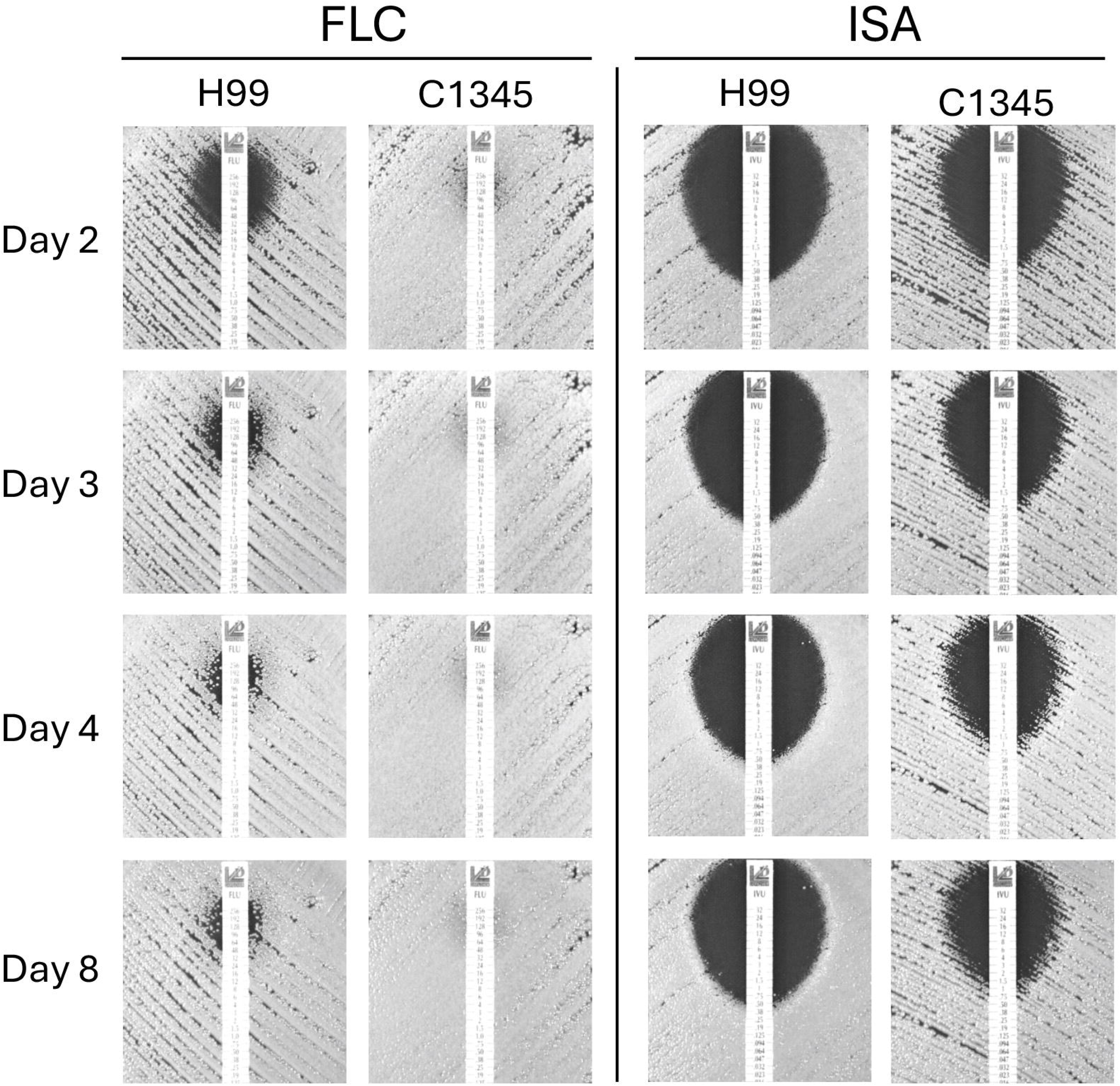
*C. neoformans* wild type (strain H99) and the mutant with an additional copy of *ERG11* (strain C1345) were subject to the MIC Test Strip Assay. Strains were subject to FLC or ISA-based assays on YPD agar at 30°C. Plates were photographed after 2, 3, 4, and 8 days of incubation. FLC produced relatively narrow inhibition zones in H99, with little to no discernible inhibition observed in C1345. In contrast, ISA produced distinct inhibition zones in both strains, although C1345 generally exhibited smaller zones than H99. ISA inhibition remained evident throughout the incubation period, while the FLC inhibition boundaries became less distinct with continued incubation.

Isavuconazole also maintained more stable inhibition endpoints over time, particularly at 37°C. Between Days 2 and 8, FLC inhibition endpoints increased in all three H99 replicates and two of the three C1345 replicates, whereas ISA endpoints remained unchanged in H99 and increased only slightly in C1345.

As a complementary approach, we also subjected the strain C1345 to FLC, ISA, and VOR-based disk diffusion assays conducted at either ∼25°C or 30°C. Under both temperature conditions, FLC or VOR treatment of the strain that possesses the second copy of *ERG11* resulted in increased chance of resistance development evident by larger number of colonies within the ZOI, as compared to similar treatments of the H99 reference strain (Figure S5). In contrast, the effect of the extra copy of *ERG11* was not evident when cells were treated with ISA (Figure S5). These findings suggest that an extra copy of *ERG11* influences susceptibility towards ISA but this effect appears to be less pronounced as compared to the effect on the susceptibility towards FLC or VOR.

To further test if more complex aneuploidies are associated with ISA-based resistance, ISA-resistant populations were selected by re-occurrent exposures to the drug and populations of cells that showed significantly higher resistance were subject to DNA sequencing to detect all potential responsible aneuploidies. As initially colonies within the ISA-based ZOI were rarely found, for the first re-exposure, cells were collected from the edge of the ZOI and exposed again to the drug in disk diffusion assay. Upon this second exposure to ISA, small colonies close to the edge of ZOI were observed indicative of an increased tolerance and/or resistance level (Figure 7). At day 9 of incubation, 10 random areas were selected within the ZOI that contained small colonies and the cells were collected from those areas and re-exposed to ISA-based disk diffusion assay (Figure S6A). Disk diffusion assays conducted with the cells derived from those 10 independent swaps revealed significantly decreased sizes of ZOI (increased resistance) (Figure S6B). However, in contrast to resistant cells re-exposed to FLC (Figure 7) no colonies within those small-sized ZOI regions were detected (no evidence of tolerance) (Figure S6B). To further enrich for resistance against ISA, cells from edge of 5 of the 10 ZOIs were subjected to a disk diffusion assay and also tested with E-Test strips to obtain the numerical values reflective of the MIC. Whereas the control strain (no prior drug exposure) revealed an MIC value of ∼0.5 µg/mL with a clear-cut relatively large ZOI, the resistant isolates presented dense and continuous growth with no well-defined ZOI, indicative of high MIC values (Figure S6C).

Genomic DNA was extracted from the five ISA-resistant cell populations and whole-genome sequencing was performed to define possible genetic mutations or chromosomal changes responsible for increased resistance. As expected for azole resistance in *C. neoformans*, all five populations of cells were aneuploids. Strikingly, all five populations revealed similar aneuploidy pattern with four chromosomes showing an increased copy number (Figure 9). Specifically, Chromosomes 1, 4, 6, and 10 showed altered coverage profiles. Notably, one of the samples exhibited a unique pattern with shifts across these four chromosomes, suggesting unusual copy number changes or mixed populations. Importantly all four aneuploidies have been described previously in FLC resistant *C. neoformans* (Yang et al., 2021). These findings suggest that the chromosomal regions involved in ISA resistance in *C. neoformans* are no different from those implicated in FLC resistance.

**Figure 9.**
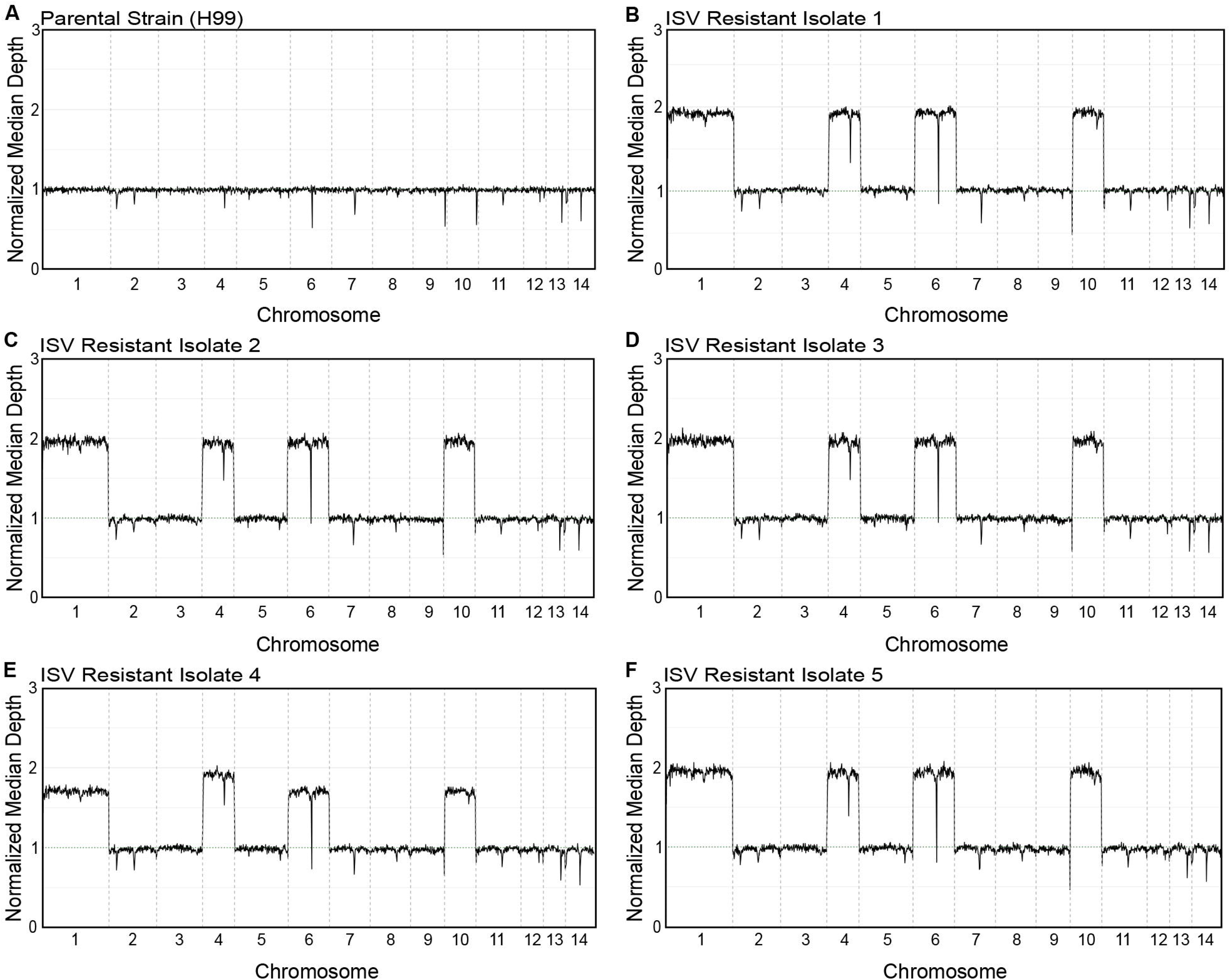
Aneuploidy patterns of 5 ISA resistant isolates of *C. neoformans* derived from strain H99. Chromosomes 1, 4, 6, and 10 showed altered coverage profiles for all isolates. Notably, one of the samples exhibited a unique pattern with shifts across three of the four chromosomes, suggesting a mixed population with reduced copy number of those three chromosomes.

## Conclusions

Taken together, our *in vitro* data suggest that the treatment of *C. neoformans* with ISA leads to less frequent occurrence of resistance as compared to FLC and VOR. Among the three drugs, ISA appears optimal and FLC appears the least effective in terms of resistance development. Furthermore, the basis for the less frequent development of resistance towards ISA appears to be a combination of several factors, including relatively higher stability, more pronounced negative effects on cell morphology, and higher fungicidal activity, which potentially may reduce the initial pool of cells based on which resistance may develop. The analysis of the ploidy among the ISA-resistant populations suggests that resistance to ISA involves duplication of chromosomes 1, 4, 6, and 10, which have been previously reported with respect to resistance to FLC (Sionov *et al*., 2010, Montoya *et al*., 2025). Duplication of chromosome 1 is sufficient to sustain growth of the entire population of *C. neoformans* exposed to FLC at the MIC established before the initial FLC exposure (Sionov *et al*., 2010). It is possible that unlike for FLC, initial development of resistance to ISA requires duplication of more chromosomes, in addition to chromosome 1. This is supported by the fact that while an extra copy of *ERG11* increases frequency of resistance development to FLC, it has a lesser effect on resistance towards ISA.

A recently published study suggested *C. neoformans* can acetylate FLC which in principle diminishes its inhibitory effects (Gouveia-Eufrasio *et al*., 2026). It is possible that acetylation of ISA by *C. neoformans* is less effective and/or such modification does not lead to diminishment of inhibitory activity of ISA, which could also contribute to a lower potential for the emergence of ISA-derived resistance in this species.

Overall, the results presented here suggest ISA is a superior antifungal agent against *C. neoformans* relative to other azoles, especially FLC. In fact, FLC, which is currently an azole utilized against cryptococcosis, appears as the least optimal of the 3 oral clinical drugs tested here (ISA, FLC, VOR). This conclusion is based on the following specific features of ISA in comparison to FLC: 1. Less pronounced ISA resistance/tolerance, 2. Better stability of ISA, 3. More pronounced perturbation of *C. neoformans* morphology upon ISA treatment, 4. Minimal cross-resistance from FLC, or VOR-derived resistant strains. 5. Relatively fast loss of acquired ISA resistance upon passaging in drug-free media.

## Acknowledgements

The authors thank Dr. Huei-Fung Tsai, Dr. Yun Chang, and Dr. Kyung J. Kwon-Chung from the National Institute of Allergy and Infectious Diseases, Laboratory of Clinical Immunology and Microbiology, Molecular Microbiology Section, for providing the *C. neoformans* strain C1345.

## References

1. Altamirano S, Fang D, Simmons C, Sridhar S, Wu P, Sanyal K & Kozubowski L (2017) Fluconazole-Induced Ploidy Change in Cryptococcus neoformans Results from the Uncoupling of Cell Growth and Nuclear Division. mSphere 2.

2. Bastos RW, Carneiro HCS, Oliveira LVN, et al. (2018) Environmental Triazole Induces Cross-Resistance to Clinical Drugs and Affects Morphophysiology and Virulence of *Cryptococcus gattii* and C. neoformans. Antimicrobial agents and chemotherapy 62.

3. Berman J & Krysan DJ (2020) Drug resistance and tolerance in fungi. Nat Rev Microbiol 18: 319–331.

4. Chang CC, Harrison TS, Bicanic TA, et al. (2024) Global guideline for the diagnosis and management of cryptococcosis: an initiative of the ECMM and ISHAM in cooperation with the ASM. Lancet Infect Dis 24: e495–e512.

5. Chen YC, Chang TY, Liu JW, Chen FJ, Chien CC, Lee CH & Lu CH (2015) Increasing trend of fluconazole-non-susceptible *Cryptococcus neoformans* in patients with invasive cryptococcosis: a 12-year longitudinal study. BMC Infect Dis 15: 277.

6. Cingolani P, Platts A, Wang le L, Coon M, Nguyen T, Wang L, Land SJ, Lu X & Ruden DM (2012) A program for annotating and predicting the effects of single nucleotide polymorphisms, SnpEff: SNPs in the genome of Drosophila melanogaster strain w1118; iso-2; iso-3. Fly (Austin) 6: 80–92.

7. Danecek P, Auton A, Abecasis G, et al. (2011) The variant call format and VCFtools. Bioinformatics 27: 2156–2158.

8. Denning DW (2024) Global incidence and mortality of severe fungal disease. Lancet Infect Dis 24: e428–e438.

9. Drakulovski P, Krasteva D, Bellet V, Randazzo S, Roger F, Pottier C & Bertout S (2023) Exposure of *Cryptococcus neoformans* to Seven Commonly Used Agricultural Azole Fungicides Induces Resistance to Fluconazole as Well as Cross-Resistance to Voriconazole, Posaconazole, Itraconazole and Isavuconazole. Pathogens 12.

10. Gerstein AC, Rosenberg A, Hecht I & Berman J (2016) diskImageR: quantification of resistance and tolerance to antimicrobial drugs using disk diffusion assays. Microbiology (Reading) 162: 1059–1068.

11. Gouveia-Eufrasio L, Freitas GJC, Silva DLD, et al. (2026) Acetylation-mediated fluconazole inactivation: A novel antifungal resistance mechanism. Drug Resist Updat 85: 101359.

12. Huang Y, Zhang Y, Yang S, et al. (2024) Epidemiology of cryptococcal meningitis and fluconazole heteroresistance in *Cryptococcus neoformans* isolates from a teaching hospital in southwestern China. Microbiol Spectr 12: e0072524.

13. Illnait-Zaragozi MT, Martinez GF, Curfs-Breuker I, Fernandez CM, Boekhout T & Meis JF (2008) In Vitro activity of the new azole isavuconazole (BAL4815) compared with six other antifungal agents against 162 *Cryptococcus neoformans* isolates from Cuba. Antimicrobial agents and chemotherapy 52: 1580–1582.

14. Janbon G, Ormerod KL, Paulet D, et al. (2014) Analysis of the genome and transcriptome of *Cryptococcus neoformans* var. *grubii* reveals complex RNA expression and microevolution leading to virulence attenuation. PLoS genetics 10: e1004261.

15. Jezewski AJ, Ristow LC & Krysan DJ (2023) Carbon Dioxide Potentiates Flucytosine Susceptibility in *Cryptococcus neoformans*. Microbiol Spectr 11: e0478322.

16. Lewis JS, 2nd, Wiederhold NP, Hakki M & Thompson GR, 3rd (2022) New Perspectives on Antimicrobial Agents: Isavuconazole. Antimicrobial agents and chemotherapy 66: e0017722. Li H & Durbin R (2009) Fast and accurate short read alignment with Burrows-Wheeler transform. Bioinformatics 25: 1754–1760.

17. Li H, Handsaker B, Wysoker A, Fennell T, Ruan J, Homer N, Marth G, Abecasis G, Durbin R & Genome Project Data Processing S (2009) The Sequence Alignment/Map format and SAMtools. Bioinformatics 25: 2078–2079.

18. McKenna A, Hanna M, Banks E, et al. (2010) The Genome Analysis Toolkit: a MapReduce framework for analyzing next-generation DNA sequencing data. Genome research 20: 1297–1303.

19. Montoya MC, Wilhoit K, Murray D, Perfect JR & Magwene PM (2025) Genome restructuring and lineage diversification of *Cryptococcus neoformans* during chronic infection of human hosts. Cell Rep 44: 116103.

20. Moreira IMB, Sousa NSO, Almeida JDR, et al. (2025) Fluconazole Resistance and Heteroresistance in *Cryptococcus* spp.: Mechanisms and Implications. Rev Soc Bras Med Trop 58: e002002025.

21. Ngamskulrungroj P, Chang Y, Hansen B, Bugge C, Fischer E & Kwon-Chung KJ (2012) Characterization of the chromosome 4 genes that affect fluconazole-induced disomy formation in *Cryptococcus neoformans*. PLoS ONE 7: e33022.

22. O’Kelly B, Mohamed A, Bergin C, Lyons F, Rogers TR, O’Connell B & Devitt E (2021) Successful Treatment of Cryptococcal Meningitis and Cryptococcoma with Isavuconazole in a Patient Living with HIV. J Fungi (Basel) 7.

23. Otto WR, Arendrup MC & Fisher BT (2023) A Practical Guide to Antifungal Susceptibility Testing. J Pediatric Infect Dis Soc 12: 214–221.

24. Peng CA, Gaertner AAE, Henriquez SA, Fang D, Colon-Reyes RJ, Brumaghim JL & Kozubowski L (2018) Fluconazole induces ROS in *Cryptococcus neoformans* and contributes to DNA damage in vitro. PLoS ONE 13: e0208471.

25. Perfect JR (2006) Cryptococcus neoformans: the yeast that likes it hot. FEMS yeast research 6: 463–468.

26. Perfect JR (2017) The antifungal pipeline: a reality check. Nat Rev Drug Discov 16: 603–616.

27. Piggott T, Moja L, Huttner B, Okwen P, Raviglione MCB, Kredo T & Schunemann HJ (2024) WHO Model list of essential medicines: visions for the future. Bull World Health Organ 102: 722–729.

28. R Core Team (2023) R: A language and environment for statistical computing p. pp.

29. Rajasingham R, Smith RM, Park BJ, Jarvis JN, Govender NP, Chiller TM, Denning DW, Loyse A & Boulware DR (2017) Global burden of disease of HIV-associated cryptococcal meningitis: an updated analysis. Lancet Infect Dis 17: 873–881.

30. Schwartz S, Cornely OA, Hamed K, Marty FM, Maertens J, Rahav G, Herbrecht R & Heinz WJ (2020) Isavuconazole for the treatment of patients with invasive fungal diseases involving the central nervous system. Med Mycol 58: 417–424.

31. Sionov E, Chang YC, Garraffo HM & Kwon-Chung KJ (2009) Heteroresistance to fluconazole in *Cryptococcus neoformans* is intrinsic and associated with virulence. Antimicrobial agents and chemotherapy 53: 2804–2815.

32. Sionov E, Lee H, Chang YC & Kwon-Chung KJ (2010) *Cryptococcus neoformans* overcomes stress of azole drugs by formation of disomy in specific multiple chromosomes. PLoS pathogens 6: e1000848.

33. Smith KD, Achan B, Hullsiek KH, et al. (2015) Increased Antifungal Drug Resistance in Clinical Isolates of *Cryptococcus neoformans* in Uganda. Antimicrobial agents and chemotherapy 59: 7197–7204.

34. Thompson GR, 3rd, Rendon A, Ribeiro Dos Santos R, et al. (2016) Isavuconazole Treatment of Cryptococcosis and Dimorphic Mycoses. Clin Infect Dis 63: 356–362.

35. Wickham H (2016) ggplot2 : Elegant Graphics for Data Analysis. p.^pp. 1 online resource (XVI, 260 pages 232 illustrations, 140 illustrations in color. Springer International Publishing : Imprint: Springer,, Cham.

36. Wickham H & Bryan J (2025) readxl: Read Excel files p. pp.

37. Wickham H, Romain F, Henry L, Müller K & Vaughan D (2023) dplyr: A grammar of data manipulation. p. pp.

38. Yang F, Gritsenko V, Lu H, Zhen C, Gao L, Berman J & Jiang YY (2021) Adaptation to Fluconazole via Aneuploidy Enables Cross-Adaptation to Amphotericin B and Flucytosine in *Cryptococcus neoformans*. Microbiol Spectr 9: e0072321.

