## Supplementary Figures for "Isavuconazole Is Associated with Less Frequent Emergence of Antifungal Resistance than Fluconazole in *Cryptococcus neoformans*"

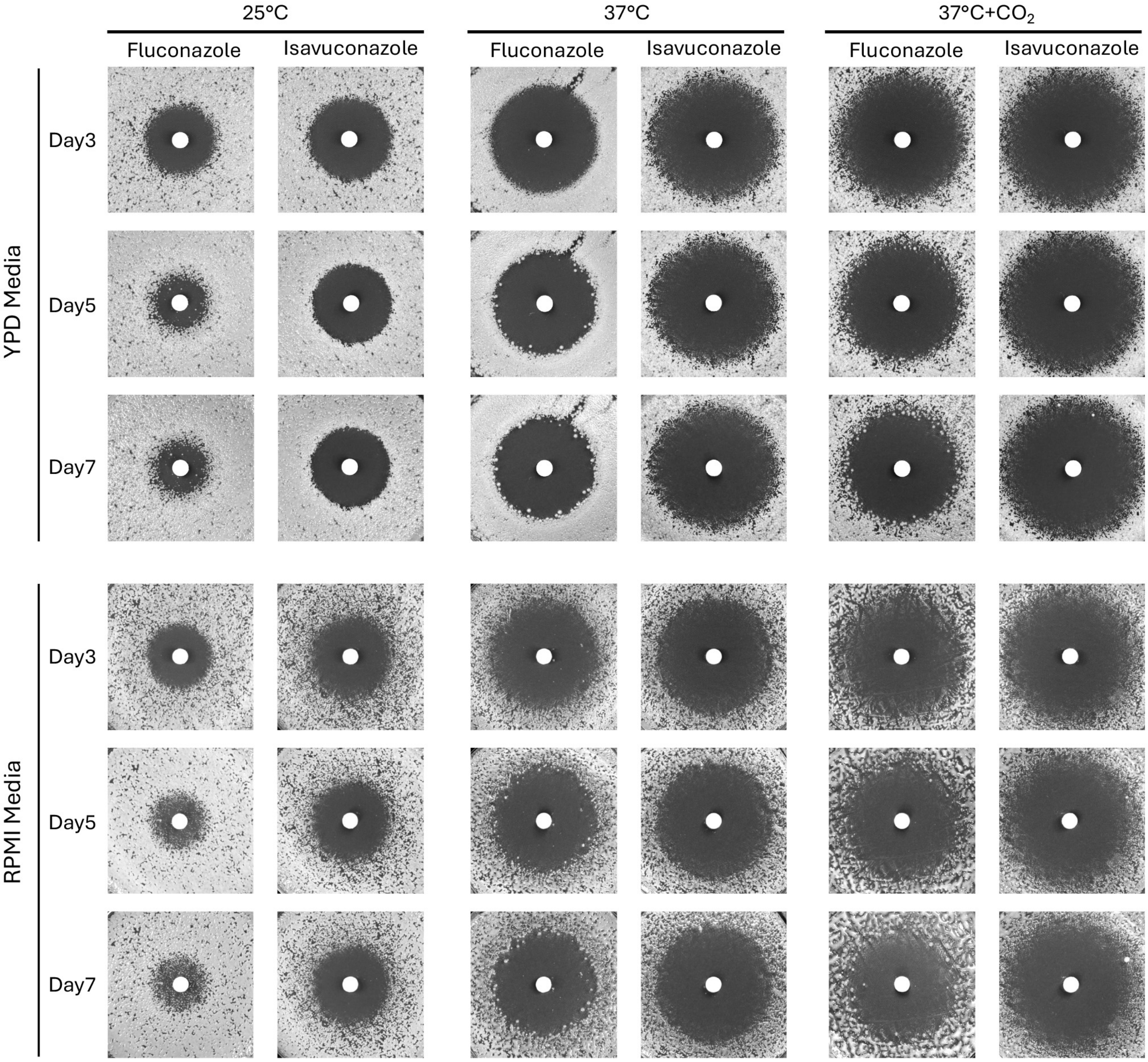


**Figure S1**. Response of *C. neoformans* (strain H99) to FLC and ISA based on disk diffusion assays performed in two types of media, YPD and RPMI, under three conditions, 25°C, 37°C, and 37°C with 5% $CO_2$.

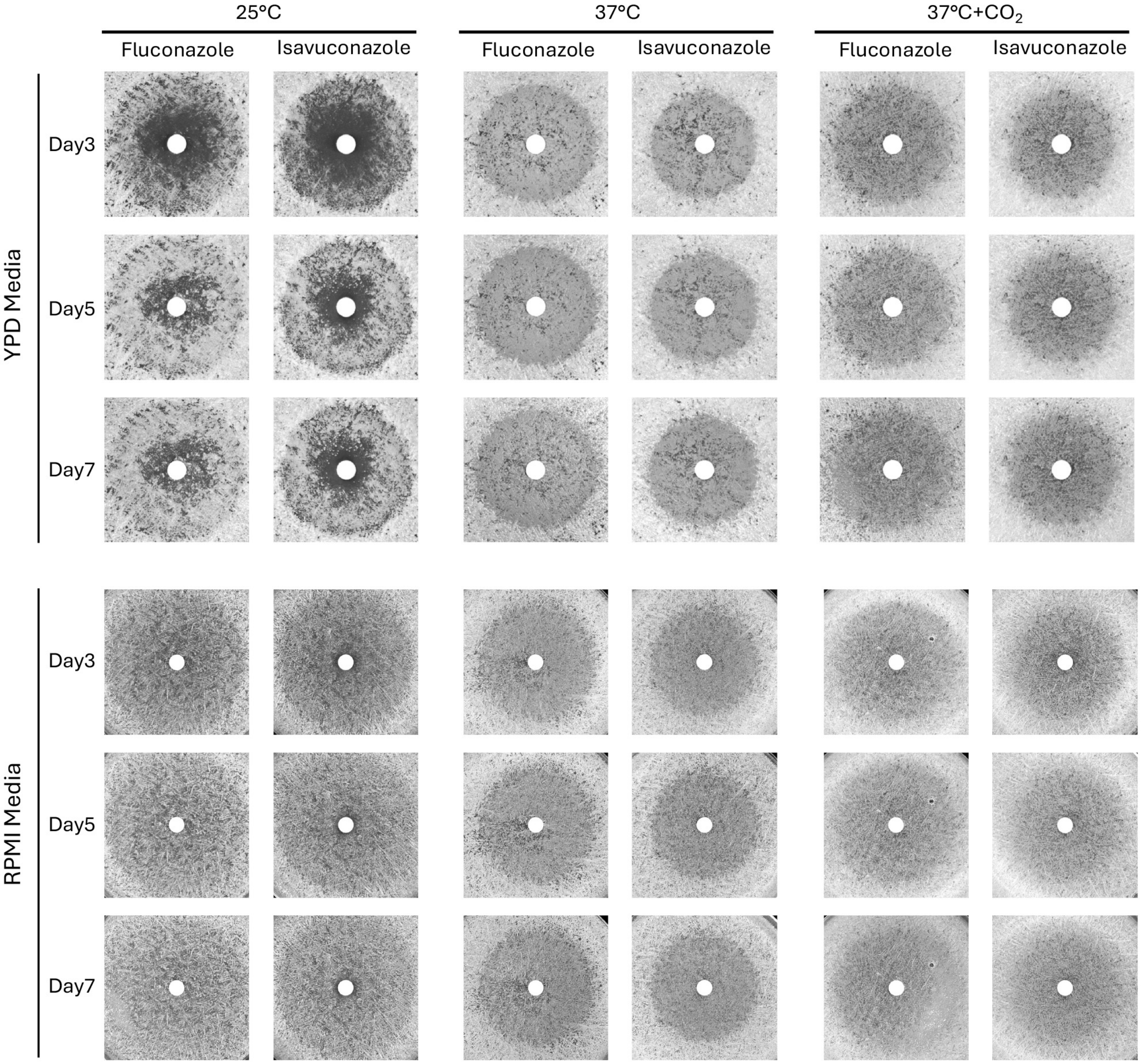


**Figure S2.** Response of *C. albicans* (strain SC5314) to FLC and ISA based on disk diffusion assays performed in two types of media, YPD and RPMI, under three conditions, 25°C, 37°C, and 37°C with 5% $CO_2$.

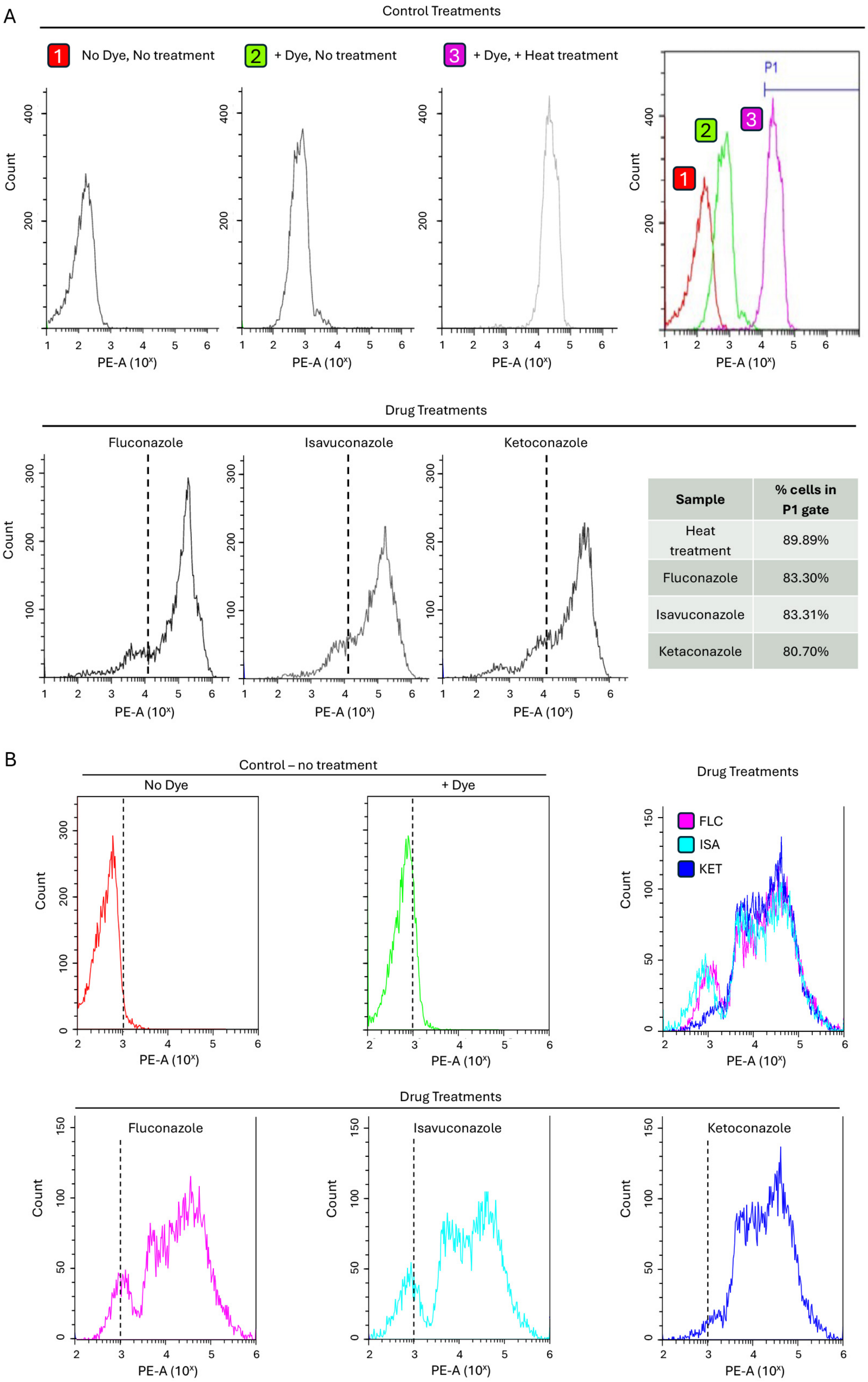


| Sample | % cells in P1 gate |
| --- | --- |
| Heat treatment | 89.89% |
| Fluconazole | 83.30% |
| Isavuconazole | 83.31% |
| Ketaconazole | 80.70% |

**Figure S3**. The effect of FLC, ISA, and KET on plasma membrane (PM) integrity and ROS levels in *C. neoformans* (strain H99). A. Cells were treated with the drugs (12 h at 30°C) and the PM integrity was assessed with flow cytometry after incubation with the propidium iodide (Dye). Three control treatments were performed: 1. Non-treated cells incubated without the PI dye, 2. Non-treated cells incubated with the PI dye, 3. Heat-treated cells (95°C, 5 min) incubated with the PI dye. B. After drug treatments as in A, cells were stained with $H_2DCFDA$ to assess the levels of ROS.

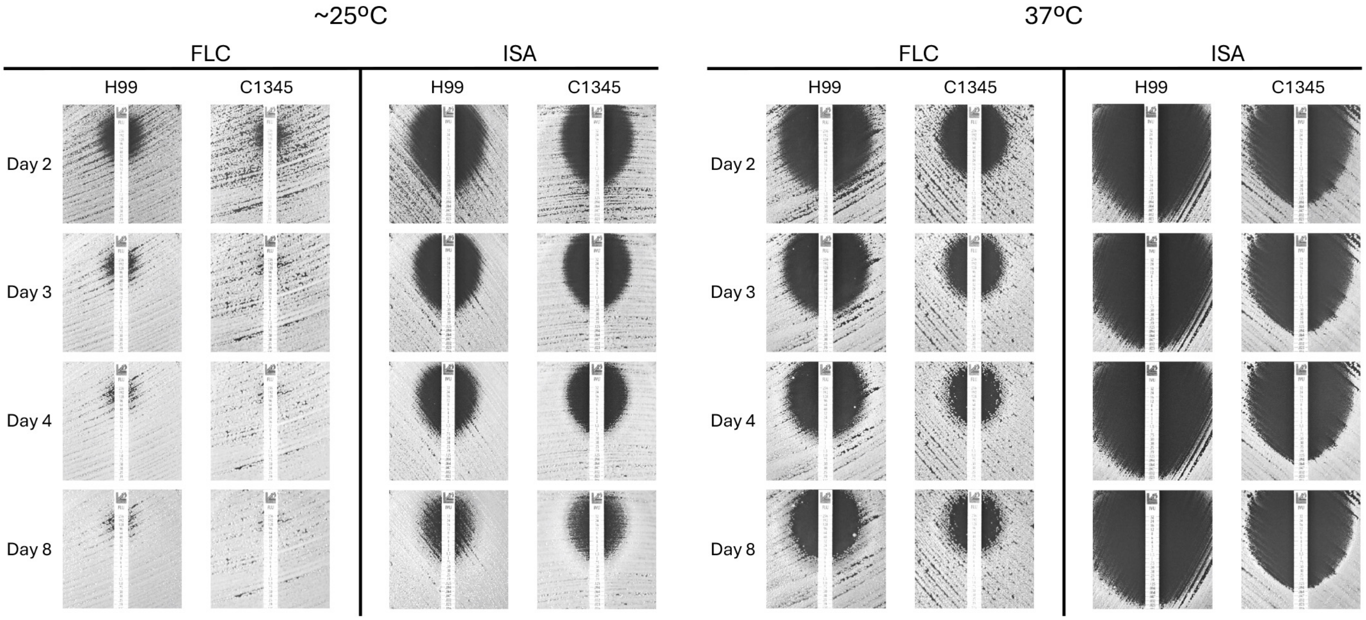



**Figure S4.** *C. neoformans* wild type (strain H99) and the mutant with an additional copy of ERG11 (strain C1345) following exposure to FLC or ISA on YPD agar at ~25°C or 37°C. Plates were photographed after 2, 3, 4, and 8 days of incubation. At ~25°C, FLC produced limited inhibition in H99 and little to no distinguishable inhibition in C1345, whereas ISA produced clearly defined inhibition zones in both strains. ISA inhibition zones became progressively smaller with prolonged incubation, accompanied by increased growth near the zone boundaries and occasional colonies within the zones. At 37°C, both drugs produced clearly defined inhibition zones, with C1345 generally exhibiting smaller zones than H99. Under FLC exposure, inhibition zones became less distinct over time, accompanied by increased growth along the zone boundaries and the appearance of discrete colonies within the zones. These colonies were particularly noticeable following prolonged incubation. In contrast, ISA inhibition zones remained comparatively stable, with substantially less colony development throughout the observation period.

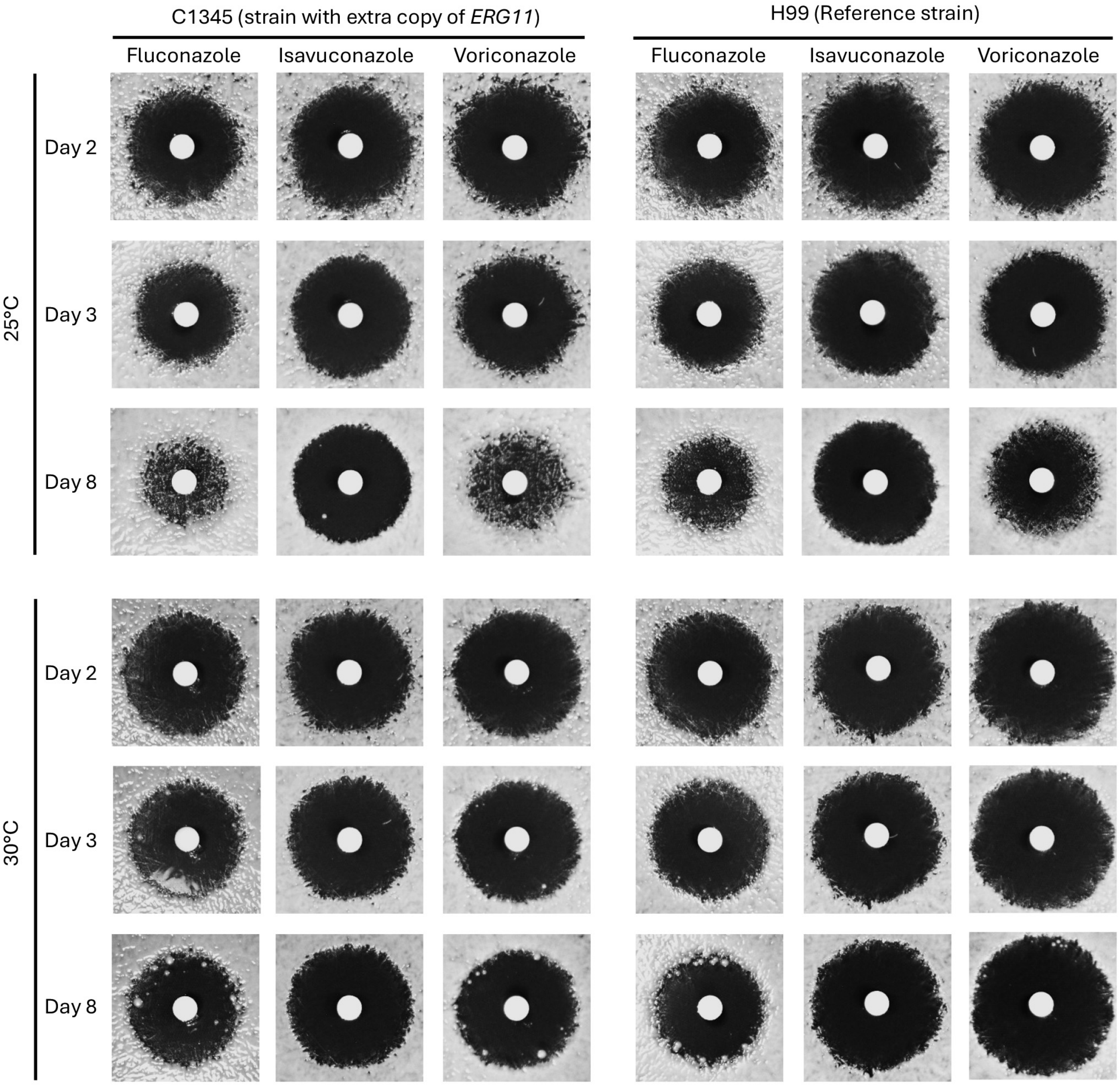


**Figure S5**. Response of *C. neoformans* reference strain (H99) and the strain that expresses an extra copy of *ERG11* (C1345) to FLC, ISA, and VOR based on disk diffusion assays performed at either 25 or 30°C. Images were taken at day 2, 3, and 8.

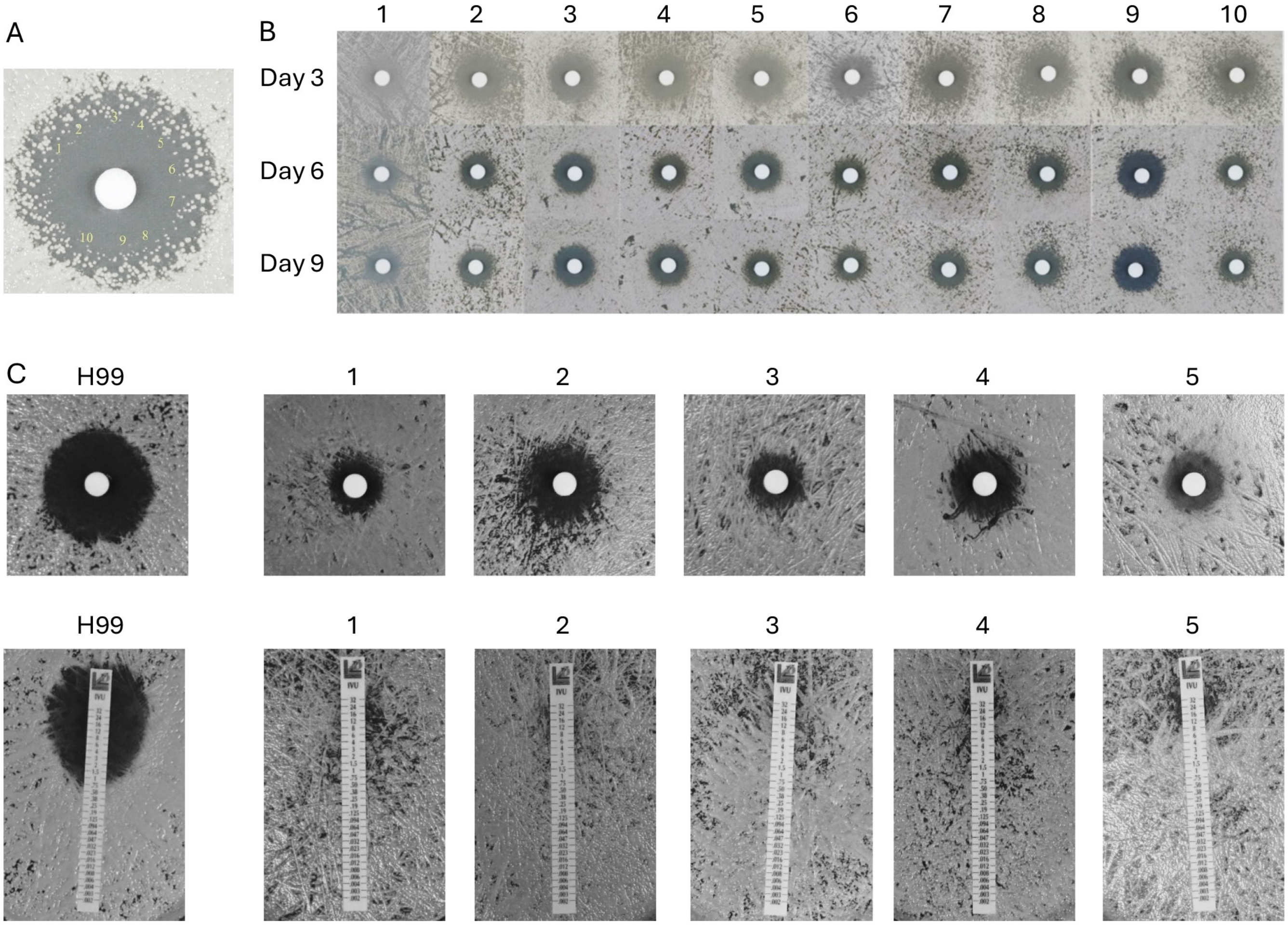


**Figure S6**. Response of *C. neoformans* reference strain (H99), and the resistant strains derived from the ZOI after exposure to ISA, to a subsequent ISA treatment. A. ZOI generated after 9 days exposure to ISA in the disk diffusion assay with indicated 10 regions from which small colonies were swapped and re-exposed to ISA as shown in B. From 5 of the ZOI regions, cells were collected from the edge of the ZOI and exposed again to ISA in either disk diffusion assay or in the E-Test assay as shown in C.
