## Supplementary Table 1 for "Isavuconazole Is Associated with Less Frequent Emergence of Antifungal Resistance than Fluconazole in *Cryptococcus neoformans*"

**Table S1.** Final working concentrations used throughout the plate-based assays

| Azole | Stock Concentration (mg/mL) | DMSO Added (µL) | Stock Added (µL) | Final Working Concentration (mg/mL) |
| --- | --- | --- | --- | --- |
| Isavuconazole | 10 | 26 | 4 | 1.33 |
| Voriconazole | 10 | 29 | 1 | 0.33 |
| Ketaconazole | 10 | 25 | 5 | 1.66 |
| Efinoconazole | 10 | 99 | 1 | 0.1 |
| Fluconazole | 50 | 18 | 12 | 20 |
| Difeneconazole | 10 | 97 | 3 | 0.3 |
| Propiconazole | 10 | 27 | 3 | 1 |
| Cyproconazole | 10 | 26 | 4 | 1.33 |
| Tebuconazole | 10 | 26 | 4 | 1.33 |
| Myclobutanil | 10 | 22 | 8 | 2.66 |
